# An endogenous viral capsid-derived gene in the nervous systems of coleoid cephalopods

**DOI:** 10.64898/2026.12.11.773465

**Authors:** Aalok Varma, Nina G. Bozhanova, Jacqueline F. Morris, Loren L. Looger

## Abstract

Cephalopods like octopus and squid are eccentric marine mollusks that showcase numerous unique properties and behaviors. Here we discover and characterize another cephalopod novelty – a highly conserved family of endogenous viral elements (EVEs) derived from ancestral parvoviral capture events. These elements are homologous to the capsid (cap) protein of adeno-associated viruses (AAVs) and are strongly selected for at the amino acid level to have full coding sequences homologous to the VP1 or VP2 isoforms of the AAV cap protein. These EVEs, which we call cephAAVs, are enriched in nervous tissue, especially in a region considered to be the cephalopod homolog of the vertebrate hippocampus. The protein products of these EVEs are predicted to be compatible with formation of AAV nucleocapsid-like structures. We speculate that cephAAVs might form capsid-like structures carrying nucleic acid cargo, as with the captured retroviral capsid elements Arc (vertebrates) and dArc (arthropods), two independently repurposed retrotransposons that form virus-like capsids that carry mRNA cargo between cells.

## Introduction

Soft-bodied (coleoid) cephalopods, which include squids, octopuses, and cuttlefish, are marine mollusks with numerous unusual traits, including large brains, camera-type eyes, high levels of transcriptional recoding *via* RNA editing^1,2^, and complex behaviors such as dynamic camouflage^3,4^. These features have made them attractive for neuroscience research, and indeed, squids have historically been crucial for the advancement of fundamental neurobiology, *e.g.*, the characterization of action potentials. However, these animals have been challenging to raise and breed under controlled lab environments due to a variety of factors, which is why they have long been overlooked as model organisms. Recent advances in animal husbandry^5,6^; genome sequencing, assembly, and annotation^7–9^; gene editing^10,11^; and transgenesis^12^ have renewed interest in cephalopods as models for developmental biology and neuroscience. A key resource that is currently missing from the genetic toolkit in cephalopods is viral transduction. Even with viable transgenesis (which has seen some recent success^12^ but does not currently exist for most cephalopods), viral transduction is appealing for a number of reasons: 1) Expression is rapid and targetable both spatially and genetically, 2) Viruses are easy and cheap to generate, typically taking weeks for a few thousand dollars, whereas transgenesis can take years and many tens of thousands of dollars, 3) Viruses can easily be delivered to specific regions at specific timepoints, and 4) Once established, viral vectors are highly modular, allowing the swapping out of components to alter tropism, different promoters, including conditional and inducible ones, *etc*. Viable viral transduction would revolutionize the study of cephalopods and would lay the foundation for covering additional non-model organisms.

Adeno-associated viruses (AAVs), small dependoparvoviruses, are workhorse viral vectors for gene transduction in basic biomedical research^13,14^. Their simple genome and straightforward capsid architecture make them relatively easy to engineer, with the resulting recombinant AAV variants being widely used to express transgenes in many animal models, including rodents, primates, reptiles^15^, amphibians^16^, birds^17^, and more exotic species^18^. An added benefit to using AAVs is their biosafety: recombinant AAV viral vectors are non-replicating and safe to use at biosafety level 1. This safety and broad tissue and cell type compatibility has also led to their ubiquitous use in human gene therapy^14,19^.

Despite the safety, variety, and broad infectivity of AAVs, they have not yet successfully been used to transduce cephalopods (or any other invertebrate). In the process of trying to develop viral tools for cephalopods, we discovered a strongly conserved AAV capsid-like gene in their genomes and transcriptomes, which appears to be an ancient endogenous viral element (EVE) of parvoviral origin. This gene is present as a complete open reading frame (ORF) in every solved cephalopod genome, is strongly selected at the protein level, is highly expressed - particularly in neural tissue, and has structural similarities to capsid-like particles. Here we report the properties and expression of this gene family in cephalopods.

## Results

### Discovery of an endogenous dependoparvovirus capsid-like gene in cephalopod genomes and transcriptomes

This project began as an attempt to discover viral vectors capable of delivering payloads to cephalopods, given the difficulty in generating transgenics in these animals. The excellent performance and biosafety profile of adeno-associated virus (AAV), a dependoparvovirus with naturally circulating serovars in many species, made it a natural candidate for viral transduction in cephalopods. We and others have completely failed to transduce cephalopods with existing AAV vectors (data not shown) -perhaps not surprising given the large evolutionary distance between cephalopods and the vertebrate hosts of characterized AAVs. Thus we reasoned that a sequence homology search against reference datasets might help identify some circulating serovars that could inform our tool development. Therefore, we performed BLAST searches on reference genome (RefSeq) and transcriptome data (mostly transcriptome shotgun assembly, TSA) from diverse cephalopods, using some well-characterized AAV full-length capsid (cap; VP1) sequences as queries. Somewhat surprisingly, we found a number of hits across all cephalopod clades (**Fig. 1A**), although identity and conservation were low with the initial queries. Most hits mapped best to the N-terminus of the query VP1 *cap* sequence. These initial hits allowed us to collate complete ORFs from diverse cephalopods, which refreshingly looked much more similar to one another (**Fig. 1B; Supp. Fig. 1**) than to the original, vertebrate host-derived, queries. At this point, we reckoned that these sequences could represent: 1) AAV-like parvoviruses circulating naturally in cephalopod hosts, 2) contaminants from other sources during DNA or RNA isolation, or 3) transcribed endogenous viral elements (EVEs). Our next analysis steps sought to discern which of these scenarios best matched our observations.

**Figure 1.**
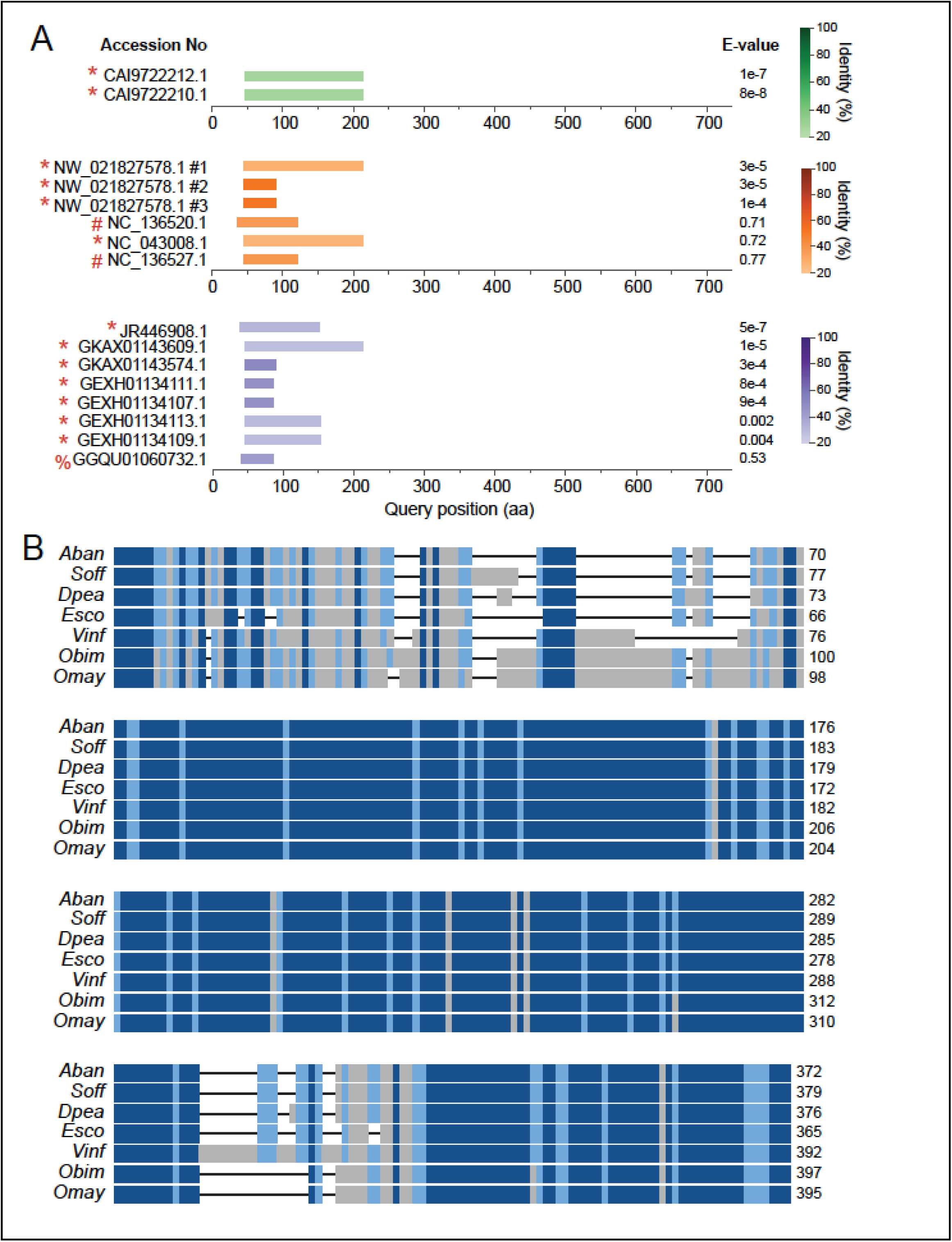
Sequence homology-based identification of AAV capsid-like sequences in cephalopods. **(A)** Local sequence alignment of cephalopod proteins via BLASTP (top/green), RefSeq reference genomes via TBLASTN (middle/orange), and Transcriptome Shotgun Assembly (TSA) via TBLASTN (bottom/purple) against the AAV2 VP1 capsid query (735 aa in length). Each horizontal bar represents the region of the query sequence covered by an individual BLAST hit, whose accession number is noted at left and expectation value (E-value) at right. Each bar is color-coded by percentage identity using the scale indicated by the colorbars on the right. The symbols to the left of each accession number indicate whether the source organism was an octopus (*), a squid (#), or a cuttlefish (%). **(B)** Multiple sequence alignment of full-length decapod-type cephAAV proteins from 7 model cephalopod species – the dwarf cuttlefish *Ascarosepion* (formerly *Sepia*) *bandense* (*Aban*), the European common cuttlefish *Sepia officinalis* (*Soff*), the longfin inshore squid *Doryteuthis* (formerly *Loligo*) *pealeii* (*Dpea*), the Hawaiian bobtail squid *Euprymna scolopes* (*Esco*), the vampire squid *Vampyroteuthis infernalis* (*Vinf*), the California two-spot octopus *Octopus bimaculoides* (*Obim*), and the Mexican four-eyed octopus/Mayan octopus *Octopus maya* (*Omay*). Alignment tiles are color-coded by identity across all sequences: positions identical across all sequences are shown in dark blue; those with ≥ 70% identity across sequences are in light blue; residues that are not conserved are in gray; gaps are shown as thin black lines. The numbers on the right indicate the residue index of the final amino acid of the individual protein sequence in that row.

Thus, we took a handful of our hit sequences (dubbed “cephAAV” genes) and BLASTed them against assembled genomes (whole-genome sequence, WGS, data). Remarkably, we found numerous cephAAV sequences in high-quality assembled genomes (many with fully assembled chromosomes), suggesting that these cephAAV sequences represent -at least in part - true EVEs. We found a large number of cephAAV sequences in the genomes, which we deemed “high-quality” based on the fact that: 1) the sequences ran from the start codon to the stop codon with no frameshifts, gaps, or regions of low-quality sequence calls, and 2) the sequences were found on a genome contig or supercontig of respectable size, usually many Mbs. Comfortingly, we found at least one high-quality, complete cephAAV hit in every coleoid cephalopod with available WGS data, suggesting that these genes are important and selected for. Furthermore, the sequences aligned with AAV capsids, either full-length VP1 or shorter VP3 sequences, suggesting that we had correctly annotated the coding sequences of the genes.

Since we found the cephAAV genes broadly across cephalopod transcriptome (RNA-seq) datasets, we sought to define the full transcripts and whether other AAV genetic elements (*e.g.*, non-structural replicase, Rep; and inverted terminal repeats, ITRs) were present. We found cephAAV in multiple TSA files, with transcripts ranging from ∼1700-3900 bp. However, we found no other obvious ORFs in the rest of the cephAAV transcripts. We also did not find clear non-structural protein (*rep*) homologs nor clear ITRs, neither in these transcripts nor in cephalopod genomes as a whole. Altogether, there were no annotations for any of the cephAAV transcripts, and we speculate that the additional sequences present on the transcripts by and large represent 5’ and 3’ untranslated regions (UTRs) and we do not analyze them further.

### CephAAV distribution and nomenclature

We found cephAAV homologues in all of Coleoidea, including Decapodiformes (Bathyteuthida - bathyal squid; Idiosepida – pygmy squid; Myopsida – coastal squid, *a.k.a.* closed-eye squid; Oegopsida – neritic squid, *a.k.a.* open-ocean squid; Sepiida – cuttlefish, bottletail, and bobtail squid; and Spirulida – ram’s horn squid [note: we have found clear hits in raw sequence read archive (SRA) data, but not in assembled datasets, and we do not consider them here]) and Octopodiformes (Octopoda - octopus and Vampyromorphida - vampire squid). We found evidence of the presence of cephAAV in Nautiloidea (nautilus) genomes as well, although the quality of those genomes is sufficiently low that we found only sequence fragments and do not consider them in this analysis.

At this point, we will note that we found two major lineages of cephAAV genes: one producing a short product (365-401 aa; median 387 aa) that we found in all decapods - the “decapod lineage”, and another producing a longer product (522-532 aa; median 528 aa) found mostly in octopods - the “octopod lineage”. Strikingly, we found decapod lineage hits in octopods, and *vice versa*, but the incidence of these was substantially lower than decapod-type hits in decapod genomes and octopod-type hits in octopod genomes, which were effectively 100%, with the omissions likely resulting from low-quality genome data hampering our searches.

Henceforth, we refer to the set of AAV-like genes in cephalopods as “cephAAVs”. When referring to a cephAAV from a particular species, we use a shorthand notation for the host’s genus and species, as follows: DpeaAAV refers to the cephAAV gene in *Doryteuthis pealeii* and ObimAAV refers to the one in *Octopus bimaculoides*. Notably, some species contained complete copies of both a decapod- and an octopod-type EVE. But, of the two lineages, we found more examples of decapod-type cephAAV sequences (37) than octopod-type (14). Therefore, we leave the decapod variant unmarked and mark the octopod-type sequences with an “[O]”. For example, EmegAAV refers to the decapod-type cephAAV variant in *Enteroctopus megalocyathus*, and EmegAAV [O] refers to the octopod-type cephAAV in the same species.

We believe that the most parsimonious explanation is that there were two independent events when a circulating parvovirus integrated into the genome of an ancestral cephalopod. Each survived nearly completely within decapods and octopods, respectively, and with some of each EVE lineage surviving the vast evolutionary distances separating octopods and decapods (∼250-350 million years). A phylogenetic tree generated from each cephAAV lineage closely resembles the derived phylogenetic tree of cephalopod evolution ( **Fig. 2A,B**), consistent with monophyletic descent of two ancestral sequences across hundreds of millions of years.

**Figure 2.**
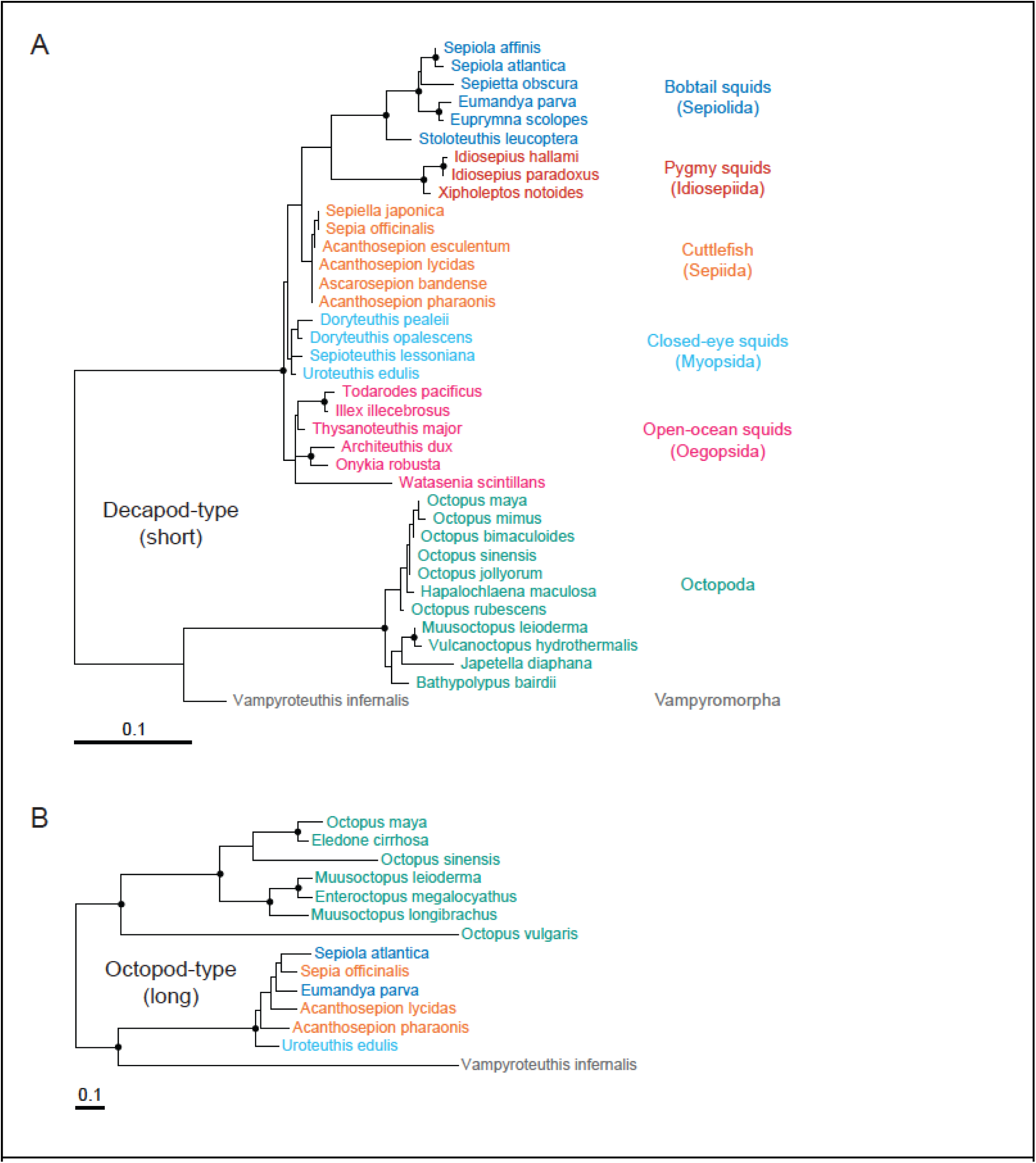
Maximum-likelihood phylogenetic tree inferred from cephAAV sequences. Midpoint-rooted maximum-likelihood phylogenetic tree of decapod-type **(A)** and octopod-type cephAAV sequences **(B)**. Species are color-coded by their taxonomic order. The scale bar indicates the number of substitutions per codon site, as inferred by the maximum-likelihood model.

### Sequence conservation of the cephAAV genes

We next set about to quantify how conserved cephAAV sequences were at the amino acid and nucleic acid level by measuring apparent mutation rate, evidence of purifying or positive selection, and any synteny or otherwise notable features of the cephAAV loci.

The decapod lineage EVE sequences were shorter, more highly conserved, and more numerous, so we began our analysis with them. Our first observation was that large stretches of the cephAAV protein sequence were very highly conserved across all cephalopod subclades (**Fig. 1B, Supp. Fig. 1**). The regions that diverged sharply were almost all glutamine/proline-rich stretches predicted to be intrinsically disordered regions (IDRs, **Supp. Fig. 2**).

To quantify how well-conserved these sequences and their derived evolutionary relationships were, we collected cDNA sequences for each cephAAV variant and computed the Ka/Ks ratio (a.k.a., ω or dN/dS)^20^, which determines the ratio of nonsynonymous substitutions to synonymous ones. This statistic provides evidence about whether sequences appear to be under selection at the protein level (e.g., translated amino acid codons are more highly conserved than their composite nucleic acid base positions), and further, whether that selection is positive (new sequences emerge and are rapidly fixed), negative (“purifying,” sequences are relatively fixed and evolve only very slowly), or neutral (sequences drift at a baseline mutation rate with little evidence of strong selection either way). The core of the decapod-type cephAAV sequence showed remarkably strong purifying selection, with ω ∼ 0.03 - 0.05 (**Fig. 3A, Supp. Table 1**); conversely, ∼6% of codons (mostly in the IDRs) showed neutral selection, with ω ∼ 1.0. We found no evidence of positive selection (ω > 1).

**Figure 3.**
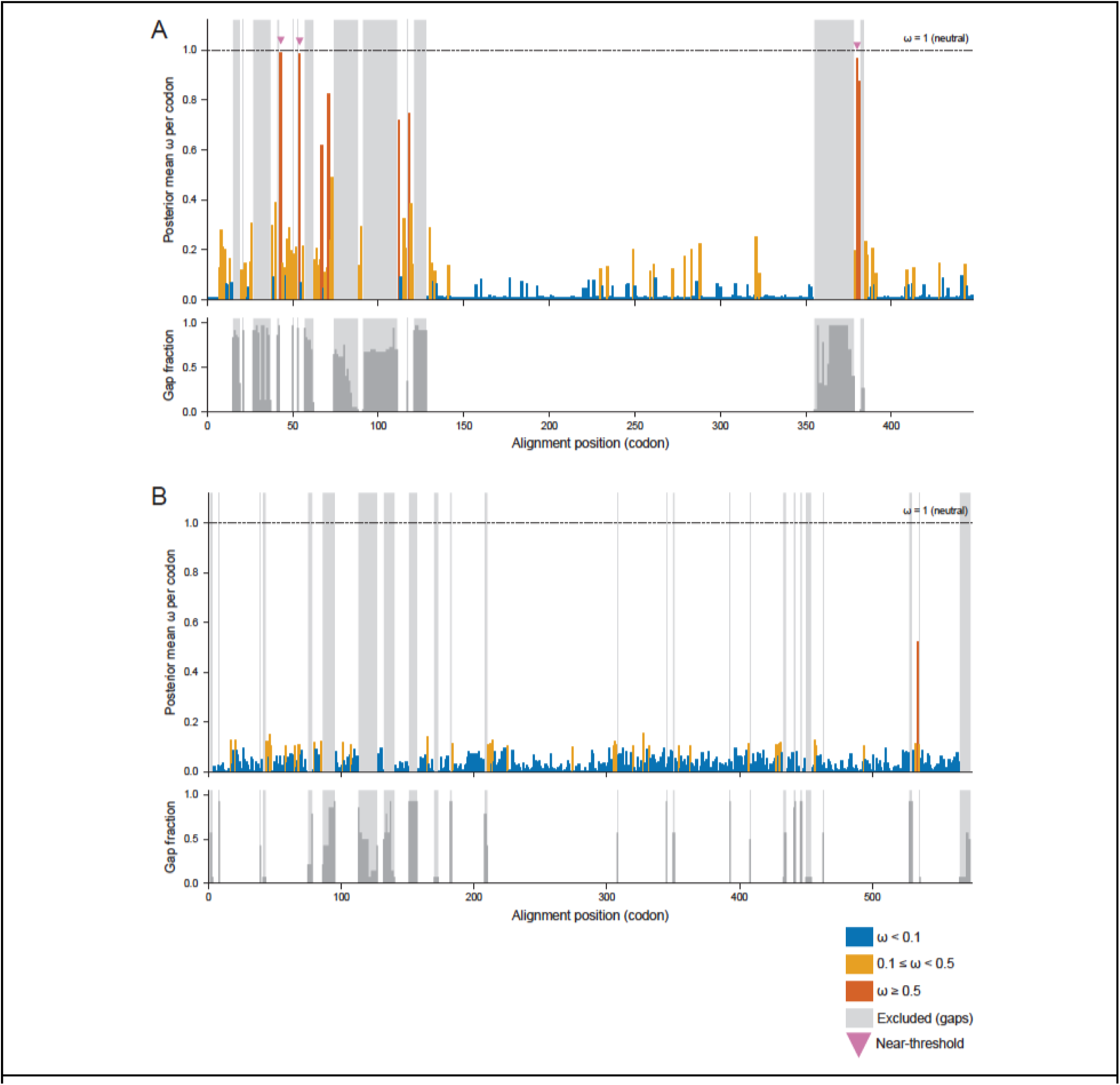
Both cephAAV lineages are under strong purifying selection. dN/dS (ω) score at each codon position along the cephAAV sequence of the decapod type (A) and the octopod type (B). The value of ω at each position is color coded by the range they fall into, as indicated by the legends alongside. Grey regions indicate gaps in most of the sequences in the alignment. No ω was calculated at these points. The horizontal dashed line indicates ω=1, i.e., neutral selection. A few codon positions in the decapod lineage had ω values close to the threshold of neutral selection, as marked by pink arrowheads. These values were not statistically significant (P-values: 0.62 - 0.75). The median ω for the decapod-type cephAAVs was 0.012 (A), whereas the median ω for the octopod-type was 0.032 (B). 81% of codons in (A) had ω < 0.1, and 92% of codons in (B) had ω < 0.1.

The separate family of octopod-type variants, although fewer in number of complete sequences, showed similar levels of conservation and clear purifying selection at the amino acid level, with ω = 0.038 across the core and a similar fraction of codons in the IDRs showing neutral selection, and no positions showing positive selection (**Fig. 3B, Supp. Table 1**).

CephAAV sequences showed similar mutation rate across the cephalopod subclades: a decapod-to-octopod comparison produces a likelihood-ratio test statistic (2ΔlnL) of 0.39, yielding a p-value of 0.53 of rejecting the null hypothesis (**Supp. Table 1**). Thus, the two cephAAV gene families appear to have been under similar evolutionary pressure during their evolution from an ancestral cephalopod through diversification and cladification of the modern cephalopod tree.

Searching cephalopod genomes with the cephAAV sequences showed that many species have one or more hits whose gene bodies contained stop codons (often multiple), frameshifts, and truncations. We currently consider these hits to represent pseudogenes of the major cephAAV gene families, although this designation is not definitive. It is important to note that every cephalopod genome we surveyed had at least one intact copy of a cephAAV gene (sometimes with both an intact decapod-type and octopod-type), with the pseudogene copies frequently, but not always, lying nearby. Some pseudogenes might in fact be intact, with the apparent problems with the genes resulting from sequencing and assembly errors rather than being biological in nature. That said, we manually inspected the reads of a handful of pseudogenes and found the stop codons, frameshifts, and indels to be generally well supported by reads and unlikely to be artifacts. Not all cephalopod genomes are well-sequenced, and several genomes have low read and assembly quality, with large gaps and frequent errors. We have steered clear of these in our analysis. From high-quality genome assemblies, we gathered 54 loci that we deemed to be cephAAV pseudogenes, and performed sequence analysis on this set. A Ka/Ks analysis produced values of ω ∼ 0.03-0.06, similar to if maybe a little higher (less selected) than the intact copies. Thus, the pseudogene sequences appear to still be under fairly strong selection, and as with the intact loci, we found only purifying selection with no evidence of positive selection.

Given the strong synteny present in some known EVEs - e.g., *Arc*, where the gene apposes that of ADGRB1 (adhesion G protein-coupled receptor B1, *a.k.a.* brain-specific angiogenesis inhibitor 1, BAI1) in essentially every solved vertebrate genome (**Supp. Fig. 3**), we searched for synteny at the cephAAV locus across cephalopod genomes. Consistent with observations that cephalopods - particularly coleoids - have much lower levels of macrosynteny and microsynteny than vertebrates (“genome scrambling”)^21^, we did not detect any obvious synteny with other viral-like elements or host genes (data not shown).

### CephAAV protein structures resemble AAV capsid components

Both decapod and octopod AAV-like gene variants show homology to known parvoviral capsids across the gene body, with highest homology to a single annotated octopus parvovirus 5722^22^, followed by several bird parvoviruses, and then to a large swathe of AAV clones. Interestingly, the single annotated octopus parvoviral genome is truncated, with no N-terminal PLA2 domain present in the sequenced clone. The other viruses, by contrast, all contain the N-terminal Ca²⁺-binding loop, the PLA2 active site, and a β-jellyroll sequence weakly homologous to solved AAV capsids.

Unlike the shorter decapod variants, the octopod-type genes have an N-terminal domain that aligns with the phospholipase 2 (PLA2) domain of the AAV VP1u region (i.e., the N-terminal sequence unique to VP1). In cephAAVs, this region is predicted to be a secreted-type phospholipase A2 with a conserved catalytic site (HDxxY) and a Ca²⁺-binding loop ([T/Y]xYCGP[F/Y]) (**Supp. Fig. 4**). This highly conserved PLA2 domain with Ca²⁺-binding loop and PLA2 active site strongly suggests a role like that in AAV, where the phospholipase activity facilitates escape of virions from the endosome following endocytosis and trafficking to the soma^23^. Furthermore, each octopod-type cephAAV from octopods has a strongly predicted nuclear localization sequence (NLS) (**Supp. Fig. 5**), indicating that the genes function at least somewhat in the nucleus. Intriguingly, the octopod-type cephAAV sequences from decapods, despite having similar sequence, lack an NLS; thus, it is apparent that the function of the octopod-lineage genes in octopods and decapods has diverged somewhat.

**Figure 4.**
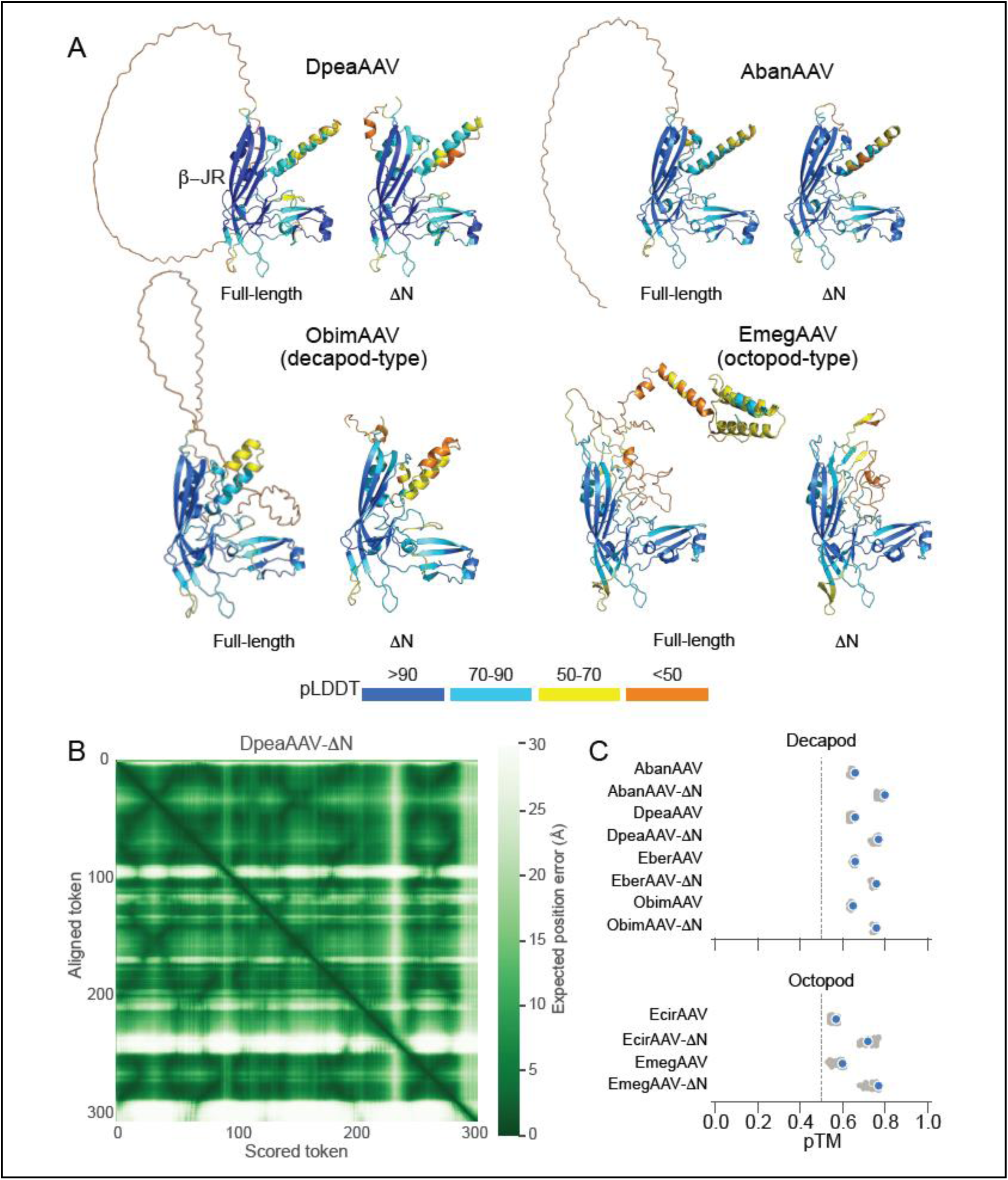
AlphaFold3 predicts tertiary structures of cephAAV monomers with high-confidence. **(A)** AlphaFold3 predictions of tertiary structures of cephAAV monomers from *D. pealeii* (DpeaAAV, top left), *A. bandense* (AbanAAV, top right), *O. bimaculoides* (ObimAAV, bottom left), and *E. megalocyathus* (EmegAAV [O], bottom right). Each prediction was performed for both full-length protein and for a truncated version without the N-terminus IDR (ΔN). Structures are color-coded by the predicted Local Distance Difference Test (pLDDT) score, as indicated by the color scheme. The highly-conserved beta-jelly roll (β-JR) fold in this structure is annotated for the DpeaAAV, and is observed in all cephAAV structure prediction models. **(B)** Predicted Alignment Error (PAE) scores for DpeaAAV-ΔN, which shows that the relative positions of domains are also confidently assigned. Gaps in the matrix correspond to loops or putative alpha-helical structures, which also had low pLDDT scores. **(C)** Distribution of pTM (predicted Template Modeling) scores for all 25 models generated for each input sequence (5 different seeds and 5 models per seed). Scores of the best model (as per the computed *ranking score*) are highlighted in blue. The cut-off score of 0.5 is indicated with a dashed line.

**Figure 5.**
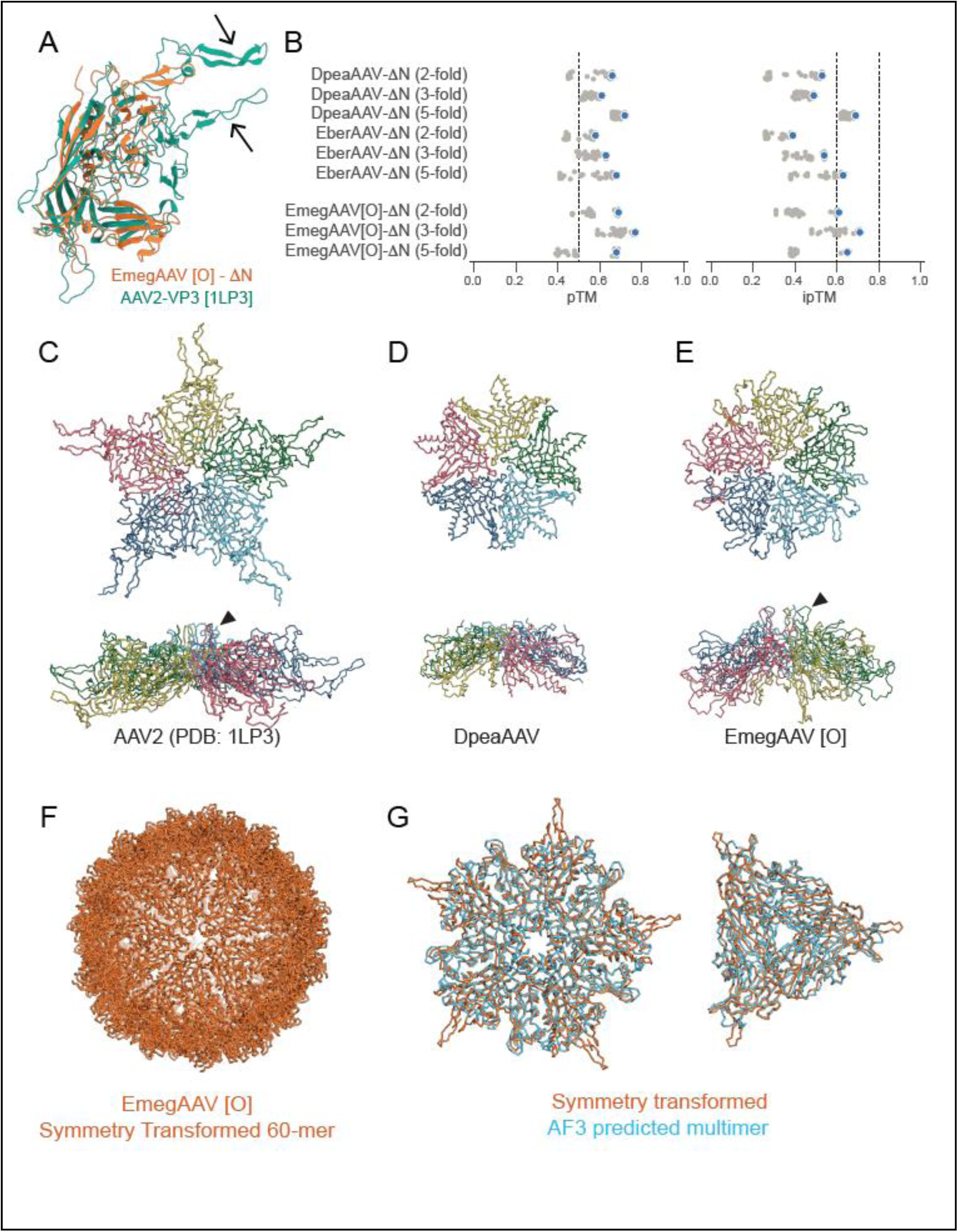
CephAAV monomeric and oligomeric structures resemble those of AAV2-VP3. **(A)** An overlay of the predicted 3D structure of monomeric EmegAAV[O]-ΔN (orange) and the crystal structure of AAV2-VP3 (green; PDB ID: 1LP3). Arrows indicate parts of tertiary structure that are unique to AAV2-VP3. **(B)** Quality of AlphaFold3 predictions of homo-oligomeric complexes of cephAAVs. Model prediction scores for each of the 25 models (5 seeds, with 5 predicted models per seed) generated by AlphaFold3 are shown, with pTM scores on the left and ipTM scores on the right. The best model, as determined by the “ranking score”, is highlighted in blue. The vertical dashed lines indicate cutoff values. For pTM scores, this is 0.5; for ipTM scores, there are two cut-off scores – a high-confidence cut-off of 0.8, and a moderate confidence cut-off of 0.6. **(C-E)** Solved homopentamer of AAV2 **(C)**, and modeled homopentamers of DpeaAAV **(D)** and EmegAAV [O] **(E).** Each of the 5 monomer chains is given a unique color. A top-down view is shown above, and a side view shown below. Arrowheads indicate a central loop in AAV2 structures that are observed in modeled EmegAAV [O] homopentamers but not in modeled DpeaAAV homopentamers. **(F)** Structure obtained by applying the symmetry transformation of AAV 60-mer capsid assembly onto the EmegAAV [O] monomer. **(G)** Overlay of the homo-oligomers predicted by the AlphaFold3 (cyan) and those from the symmetry transformed monomer (orange). The homopentamer is on the left, and the homotrimer is on the right.

Having identified sequences that are only weakly homologous in primary sequence to AAVs, but which have some conserved sequence motifs, we next asked whether these AAV cap-like genes retain structural signatures of a capsid. Specifically, are they predicted to oligomerize, and if so do those structures include 2-, 3-, and 5-fold axes characteristic of parvoviral capsids? Do they also show full viral capsid-like assemblies, which could package payload? Although obtaining cryoEM, NMR, or crystal structures of these proteins would be the ideal way to obtain structural information about these proteins, heterologous expression and purification of these proteins at scale has been challenging, although we have made some progress (data not shown). In the absence of high-quality purified protein and high-resolution structures, we turned to protein structure prediction to identify conserved structural features and to discover whether the cephAAV proteins appear to be capable of oligomerization and capsid assembly.

We used AlphaFold3^24^ to predict cephAAV structures. However, the default AlphaFold3 pipeline only found fragmented sequences in its database whose primary sequence aligned with our novel query sequences. As with our initial database queries, most sequences it found aligned only to the leading ∼120 amino acids of the octopod-type sequences (**Supp. Fig. 6**), i.e., the region with the PLA2 domain, which is a fairly highly conserved enzyme across the tree of life. Moreover, AlphaFold3 found two templates, corresponding to the capsid proteins of shrimp densoviruses (PDB: 3N7X and 6WH3), which it used to guide its prediction. In order to obtain structure predictions that were independent of forced template folds, we disabled AlphaFold3’s template search feature and provided custom multiple sequence alignments (MSAs) of the query and our curated list of reliable, complete ORFs. These MSAs had sequences with greater coverage across the entire query sequence, not just for the PLA2 domain (**Fig. 1B; Supp. Fig. 1**). With this custom MSA and no template to guide its prediction, AlphaFold3 produced structures that had high pLDDT scores, indicating a high degree of confidence in local folds (**Fig. 4A**). We obtained similar results using an alignment-independent model (ESMFold^25^) to predict CephAAV monomeric structures (data not shown). However, given query size limitations for modelling multimers with ESMFold, we decided to continue to use AlphaFold3 for all further structure modeling.

**Figure 6.**
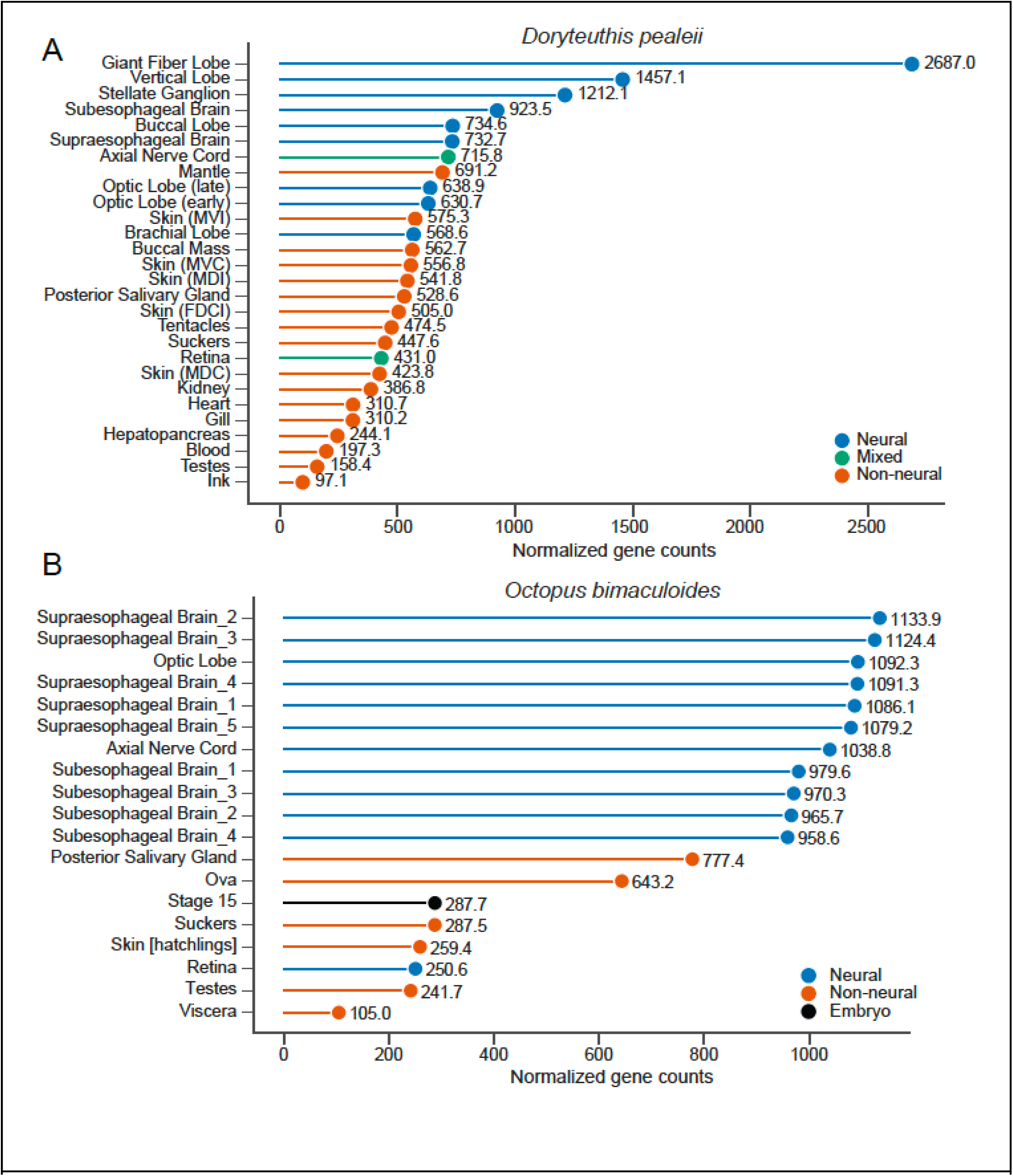
CephAAV transcripts are highly expressed in nervous systems across cephalopod lineages. Relative tissue-specific expression of DpeaAAV in adult *Doryteuthis pealeii* **(A)** and ObimAAV in adult *Octopus bimaculoides* **(B)**, sorted in descending order of normalized transcript counts from top to bottom. Each sample is color-coded by tissue type: neural (blue), non-neural (orange), and mixed (green). Note that the tissues classified as “mixed” were so classified by the depositors of the source data. All samples are of adult origin, except one from *Octopus bimaculoides* (black), which was collected from Stage 15 embryos. The exact value of normalized transcript counts are shown alongside each datapoint. MVI: Ventral Mantle Iridophore layer, MVC: Ventral Mantle Chromatophore layer, MDI: Dorsal Mantle Iridophore layer, FDCI: Dorsal Fin Chromatophore and Iridophore layers, MDC: Dorsal Mantle Chromatophore layer.

Regions of highly confident scores corresponded to the core β-jellyroll-like fold analogous to the one in the AAV capsid monomers.^26^ The decapod-type AAV-like protein monomers had a leading IDR, consistent with our predictions from primary sequence analyses (**Supp. Fig. 2**). The removal of this leading IDR did not affect the core structure’s prediction scores. Interestingly, in the octopod-type AAV-like proteins the N-terminus region was predicted to fold into a structured PLA2-like domain, albeit with low pLDDT scores (**Fig. 4A, bottom right**). This is also consistent with the primary sequence analyses that identified PLA2 and Ca^2+^-binding motifs. Structural alignment of representative predicted PLA2 domains with the canonical PLA2 fold (PDB 1POC, bee venom) shows that the domains indeed overlay with the PLA2 fold, with active site histidine/aspartate, the Ca^2+^-binding motif, and lipid-binding residues correctly positioned (**Supp. Fig. 7**). This suggests that the octopod-type protein is analogous to the AAV capsid’s full-length VP1 isoform. On the other hand, the decapod-type appears to be analogous to the shorter VP2 isoform, which has a leading N-terminus IDR that is proline-, glycine- and glutamine-rich, but neither PLA2 nor Ca-binding motifs. The ΔN sequences, then, are equivalent to the shortest (VP3) isoform of the AAV capsids.

**Figure 7.**
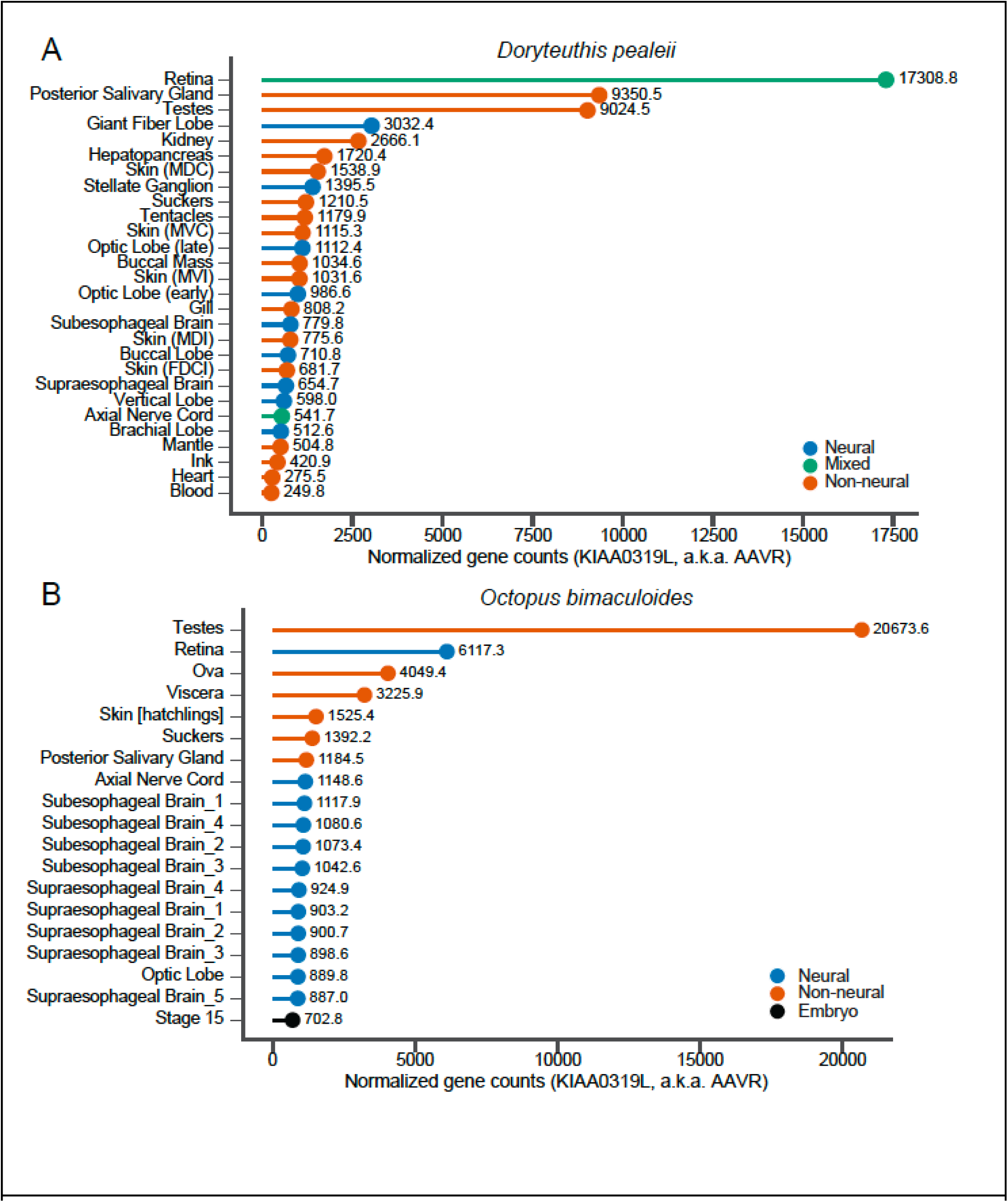
AAV receptor homologs are highly expressed in regions with low cephAAV expression. Relative tissue-specific expression of detected species-specific homologs of KIAA0319L (i.e., AAV receptor) in adult *Doryteuthis pealeii* **(A)** and *Octopus bimaculoides* **(B)**, sorted in descending order of normalized transcript counts. Samples are color-coded by tissue type: neural (blue), non-neural (orange), and mixed (green), as defined in the source datasets. As in Fig. 6, the exact value of normalized transcript counts are shown alongside each datapoint. MVI: Ventral Mantle Iridophore layer, MVC: Ventral Mantle Chromatophore layer, MDI: Dorsal Mantle Iridophore layer, FDCI: Dorsal Fin Chromatophore and Iridophore layers, MDC: Dorsal Mantle Chromatophore layer.

The models presented in **Fig. 4A** are the ones with the highest “ranking score”, a composite score used by AlphaFold to pick the best model from several independent runs, that isn’t intrinsically indicative of the properties of the individual models themselves^24^. To evaluate the prediction quality of the models, we therefore turned to the Predicted Aligned Error (PAE) and predicted Template Modeling (pTM) scores. Both these measure the model’s confidence in the relative placements of domains in the structure as a whole, unlike the pLDDT scores, which only indicate local confidence. All the cephAAV PAE matrices had a consistent structure, with highly confident domain placements of the β-strands involved in the β-jellyroll fold, and lower PAEs at the junctions linking some of the β-strands, corresponding to some less-conserved IDRs (**Fig. 4B**). Similarly, all AlphaFold3 models had pTM scores above the standard cutoff value of 0.5 (**Fig. 4C**), with higher scores for the ΔN models lacking the leading IDR. Put together, this suggests that model predictions were confident not only at the local/residue level but also globally, and that predictions were more robust for the VP3 equivalents. This is consistent with AAV and other parvoviral capsids, for which even deposited experimental cryoEM/crystal structures predominantly contain VP3 chains and not VP2 or VP1, both of which have IDRs that are too flexible to resolve.

Since AlphaFold3 predicted structures resembled AAV monomers, we wanted to check how similar the two protein structures are. To do this, we aligned our predicted cephAAV structures with the X-ray crystallographic structure^26^ of the VP3 capsid monomer of AAV2 (**Fig. 5A**). We found strong evidence of structural similarity at the atomic level for both cephAAV lineages, although the octopod cephAAV variants tended to align marginally better than the decapod variants. For instance, the alignment between EmegAAV [O] and AAV2-VP3 yielded an RMSD of 4.6 Å (192 atoms), whereas the one between DpeaAAV and AAV2-VP3 yielded an RMSD of 4.9 Å (176 atoms). Notably, a structured portion of the AAV2 VP3 capsid that is heavily involved in the formation of the homotrimer interface and is formed from a single stretch of primary amino acid sequence is missing from all cephAAV monomers (**Fig. 5A, arrows**).

Viral capsid proteins can spontaneously assemble into large oligomeric structures that encase their nucleic acid genomes, and several EVEs (e.g., Arc and bracoviruses) are known to form capsids^27–30^. Since the predicted monomeric structures of cephAAV strongly resembled that of AAV2-VP3 despite their highly divergent primary sequences, we next wanted to know whether they could potentially assemble into viral capsid-like structures. Parvoviruses are non-enveloped viruses with capsids with T=1 icosahedral symmetry^31^, which can be broken down into 2-fold, 3-fold, and 5-fold symmetries. We used AlphaFold3 to test whether cephAAVs can also form homo-dimers, -trimers, and -pentamers, and whether they are similar to the ones formed by AAVs.

Obtained complex models were evaluated using two scores: pTM and ipTM (interface predicted Template Modelling), the former of which evaluates the model’s quality as a whole and the latter the quality and confidence of the interfaces between oligomers. Although the pTMs of almost all models, for both decapod-type and octopod-type cephAAVs, exceeded the cutoff value, most ipTMs did not pass the threshold of quality (**Fig. 5B**). For the tested decapod-type cephAAVs, only pentameter formation was predicted with high confidence (0.6 < ipTM < 0.8). However, the best-scored octopod-type cephAAV was predicted to likely be able to form all three homo-oligomers (**Fig. 5B**).

We inspected the best homopentamer models produced by AlphaFold3, and compared them with the homopentamers in the solved crystal structure of an assembled AAV2 capsid (PDB: 1LP3; **Fig. 5C**). The homopentamers of both DpeaAAV (**Fig. 5D**) and EmegAAV [O] (**Fig. 5E**) looked remarkably similar to the homopentamer from the AAV2 capsid assembly, barring some missing loops in the cephAAV proteins.

Given the high confidence of AlphaFold3 interface predictions for both homopentamers and homotrimers of EmegAAV [O], we next decided to test whether this implied that it can form a capsid structure. To do so, we modeled the full EmegAAV [O] capsid by applying the symmetry transformation from the solved crystal structure of the AAV2 capsid to the predicted EmegAAV [O] monomer structure (**Fig. 5F**). From this predicted capsid structure, we isolated chains that arranged around the 5-fold and 3-fold symmetry axes of the capsid icosahedron, and compared them with the homopentamer (**Fig. 5G, left**) and homotrimer (**Fig. 5G, right**) predicted by AlphaFold3. The alignments yielded RMSD values of 2.1 Å (10,328/15,085 atoms aligned) for the homopentamer and 1.9 Å (6,605/9,051 atoms aligned) for the homotrimer. The fact that two independent methods (generating a symmetry transformation and predicting homo-oligomers) were in close alignment strongly suggests that EmegAAV [O] has the inherent capacity to form a capsid-like structure.

Applying the same symmetry transformation to a DpeaAAV monomer yielded a structure riddled with steric clashes (data not shown). And, consistent with the low interface prediction scores of the homotrimer, the best-scored DpeaAAV trimer looked like a three-part subsection of the full pentameric assembly (**Supp. Fig. 9**).

Put together, these data suggest that the octopod-type cephAAVs might be able to form capsid-like structures, but the decapod-type cephAAV variants have probably lost the ability to do so. Nevertheless, decapod-type cephAAVs appear to still be able to oligomerize into pentamers, which might be important for their current *in vivo* function.

### cephAAV transcripts are enriched in the nervous system in adult cephalopods

Having identified and characterized the sequence conservation and predicted protein structures of the captured AAV capsid-like genes in cephalopods, we turned to investigating the *in vivo* role of these EVEs. Since we found many hits in cephalopod TSA databases during our bioinformatic analyses, we were certain that cephAAV is actively transcribed. But these data did not clearly inform us about expression levels in different tissues. We thus decided to identify where and when this gene might be expressed in an animal, with the expectation that the spatial expression would provide clues to the biological function of these AAV capsid-like genes.

We first looked at publicly available transcriptome datasets from two commonly used experimental cephalopod species, namely *Doryteuthis* (formerly *Loligo*) *pealeii*^32^ and *Octopus bimaculoides*^33^. These datasets were chosen because they spanned several different tissue types and also performed stranded RNAseq. We decided to use these data to map transcript reads to the cephAAV locus of each species’s respective genome in different tissues. We first verified whether either reference genome’s annotation file had coordinates corresponding to cephAAV. Neither of these genomes did, so we added these coordinates to the annotation file before running our analysis pipelines. Note that the octopod-type cephAAV is a pseudogene in *O. bimaculoides,* so all the analyses described below are for the decapod-type cephAAV only.

The expression of cephAAV was striking: in both squid and octopus, the highest levels of cephAAV transcripts were found in neural tissues (**Fig. 6**). This was followed by certain non-neural tissues like the skin and posterior salivary glands, and finally the remaining viscera, the retina, and testes. This pattern of expression was consistent between squids and octopuses. All tissues from *D. pealeii* were collected from a single adult male^32^, whereas the neural tissues from *O. bimaculoides* were collected from one male and two females^33^, which indicates that this neural enrichment is not only consistent between species, but also independent of sex.

Among neural tissues, cephAAV expression in squids was detected (in descending order) in the giant fiber lobe, vertical lobe, stellate ganglion, subesophageal brain, buccal lobe, and supraesophageal brain ( **Fig. 6A**). In octopuses, however, the highest expression was found in the supraesophageal brain, followed by the optic lobe, axial nerve cord, and subesophageal brain (**Fig. 6B**). We think that this inversion of gene expression between supra- and sub-esophageal brain in squids and octopuses may be explained by the fact that the vertical lobe, buccal lobe, and supraesophageal brain all comprise the “supraesophageal mass”, which was likely not resolved into its component parts in *Octopus* at the time of sample collection. Furthermore, the stellate ganglion and giant fiber lobe were not part of the *Octopus* dataset we analyzed, so we cannot place their relative expression in *Octopus*.

The vertical lobe being one of the regions with the highest cephAAV expression in squids (and potentially in octopuses since it is part of the supraesophageal mass) is particularly interesting because this region is thought to be involved in learning and memory, and is considered to be the functional equivalent of the vertebrate hippocampus^34,35^. The mammalian hippocampus highly expresses a different viral capsid-like element derived from a retrotransposon (*Arc*). We do not yet know whether cephAAV and Arc serve similar functions despite their different evolutionary origins.

Given the widespread mRNA editing found in cephalopods (mostly ADAR-dependent adenosine-to-inosine, which the translation machinery reads out as A-to-G mutations)^1^, particularly in their nervous systems, we checked whether cephAAV transcripts had any sites of RNA editing and recoding. Since the data from *D. pealeii* were all acquired from a single individual and better resolved at the tissue level, we chose to analyze this dataset. We noted only one site of A-to-G mismatch between the RNA reads and the genomic sequence. This was exclusively found in neural tissues, where RNA editing levels are especially high^1,32^, which further supports its bona fide A-to-I editing origin (**Supp. Fig. 10A**). However, this edit produces a synonymous mutation that does not recode the protein (**Supp. Fig. 10B**). We cannot yet exclude the possibility that the editing site serves as a signal for post-transcriptional regulation, though.

We were curious about whether cephalopods had homologs of the vertebrate “AAV receptor”, *a.k.a.* KIAA0319L^36^. We found that they did, indeed, have annotated KIAA0319L genes. Mining RNAseq data for these putative AAV receptors revealed another interesting observation: the patterns of cephAAV and AAV receptor homolog expression are often inverted. For instance, two tissues with the highest levels of AAV receptor homolog expression in squids were the retina and testes (**Fig. 7A**), which had among the lowest levels of cephAAV expression (**Fig. 6A**). Conversely, regions like the vertical lobe, subesophageal brain, and supraesophageal brain, which had high cephAAV expression (**Fig. 6A**), had comparatively low expression of the AAV receptor homolog (**Fig. 7A**). There are certain tissues, such as the giant fiber lobe and the stellate ganglion, which had high levels of both cephAAV and the AAV receptor homolog, but the general trend of anti-correlated expression of cephAAV and the putative AAV receptor was surprisingly consistent between squids (**Fig. 6A** and **7A**) and octopuses (**Fig. 6B** and **7B**), with minor differences in the relative levels of expression across tissues.

### cephAAV expression is not exclusive to the nervous system early in development

We next decided to visualize cephAAV gene expression directly in intact animals using *in situ* hybridization chain reaction (HCR)^37^. We chose to work with developing *D. pealeii* embryos because 1) Whole-mount HCRs would offer a holistic and unbiased perspective of expression across the entire animal, 2) Embryos can be obtained in large numbers, and 3) Embryos can be raised under controlled conditions, which reduces biological variability compared to wild-caught adults with unknown life histories (the life cycle of *D. pealeii* has not been closed, so no lab-grown strains exist).

Before performing whole-mount HCRs in embryos, we first checked whether cephAAV transcripts were expressed at early developmental stages in *D. pealeii*. For this, we performed RT-PCR on total RNA collected from *D. pealeii* embryos over development. We detected cephAAV transcripts at our earliest sampled developmental stage, *i.e.*, stage 22, and found that cephAAV continues to be expressed over the next 5 days (**Supp. Fig. 11A**). Independently, we checked for DpeaAAV transcripts in a publicly available eye transcriptome dataset from *D. pealeii*^38^ and detected them in samples from stage 19-27 (**Supp. Fig. 11B**). We also noted that data from *O. bimaculoides* showed that ObimAAV transcripts were clearly detected at developmental stages as early as stage 15 (**Fig. 6B**). Together, these data confirmed that cephAAV transcripts are expressed early in development. Given their moderate expression levels in ova and low levels in the testes, we speculate that these transcripts are maternally inherited.

In order to localize cephAAV expression in the nervous system, we multiplexed our HCR experiment to include both a probe against cephAAV and a separate probe against the postmitotic neuron marker, *elavl4*. *Elav* is a pan-neuronal marker in several organisms, and we confirmed that the *elavl4* isoform is indeed almost exclusively expressed in the nervous system in adult *D. pealeii* (**Supp. Fig. 12**).

Although we were expecting to see *DpeaAAV* colocalize with the nervous system marker, we found that it is not exclusively found in the nervous system in developing embryos (**Fig. 8A**). Indeed, even the stellate ganglia, which show high DpeaAAV expression in adults, were not uniquely labelled by probes against DpeaAAV. On the contrary, we found that DpeaAAV expression in the developing embryo is not localized to any particular region, but spread broadly throughout the animal. However, we observed a specific, unique, and consistent pattern of cephAAV transcript expression in the funnel of developing squid (**Fig. 8B** and **Fig. 8C**). We are certain that the expression we observe is signal, and not noise, for the following reasons. First, we do not observe any signal in our negative controls (**Supp. Fig. 13**). Moreover, we do not observe any signal at the same location in other channels, so we can rule out fluorophore bleedthrough. We also verified that our designed probe pairs had no off-target binding that could initiate hairpin amplification, so we also rule out non-specific probe binding. Finally, the punctate expression outside the nucleus is what we would expect from mature mRNA against which our probes were generated.

**Figure 8.**
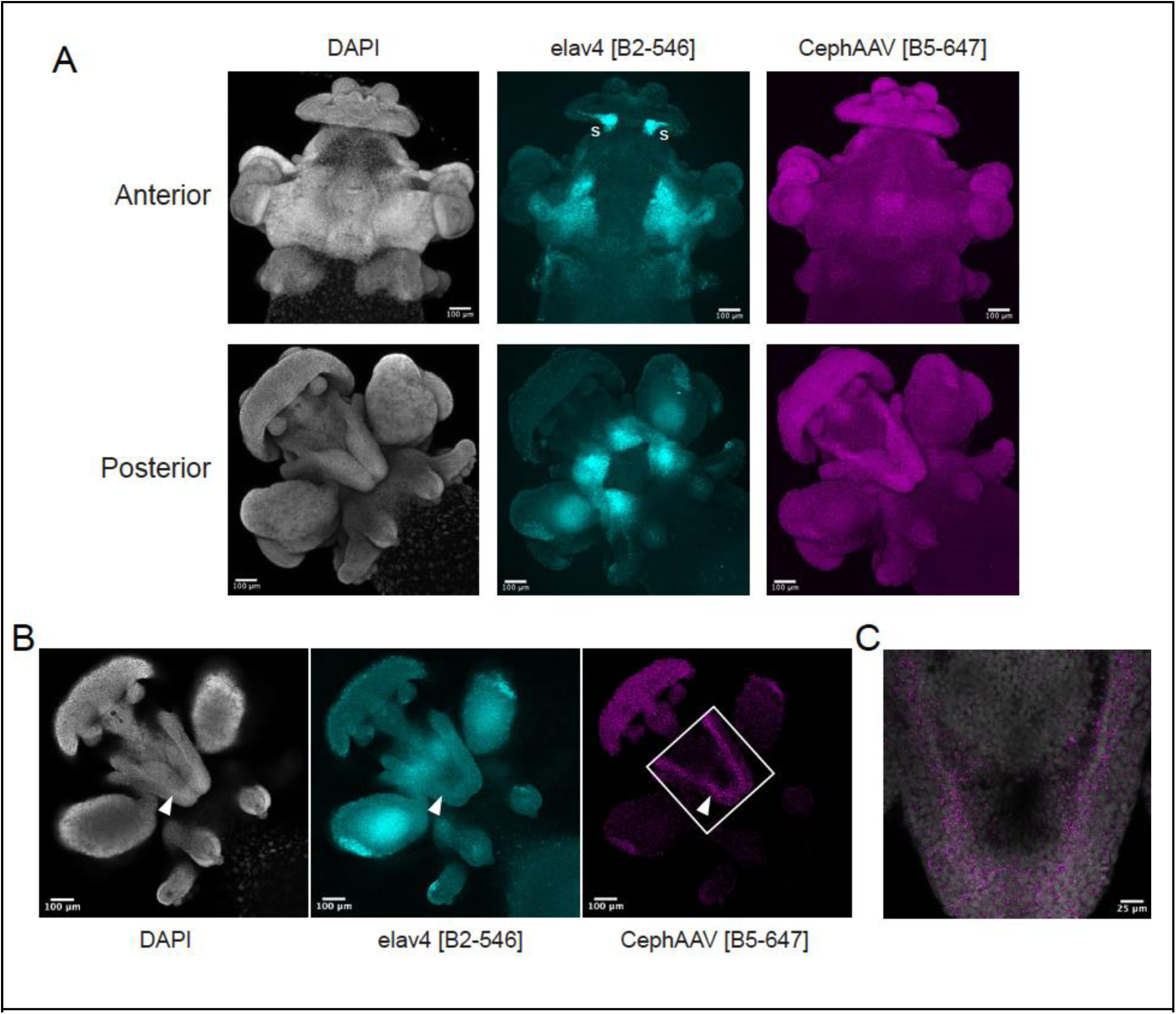
CephAAV expression is not localized to the nervous systems at early embryonic stages. **(A)** Expression of elavl4 (pan-neuronal marker) and DpeaAAV transcripts in embryonic *D. pealeii* as visualized using *in situ* HCR (Hybridization Chain Reaction). Each panel is a maximum intensity projection of the corresponding channel: DAPI (gray), *elavl4* (cyan), and *DpeaAAV* (magenta). The top row shows an anterior view of an embryo, and the bottom row shows a posterior view of a different embryo. Annotations in brackets indicate the HCR v3.0 hairpin used (B2 or B5) and the AlexaFluor variant to which it was conjugated (546 or 647). Scale bar: 100 µm. S: stellate ganglia **(B)** A selected z-slice of a labelled embryo. The white arrowhead indicates the *elavl4*- but *DpeaAAV*+ region of the funnel. Scale bar: 100 µm. **(C)** A magnified view of the region in (B) that is bounded by a white box. Gray: DAPI; Magenta: DpeaAAV transcripts. Scale bar: 25 µm.

We currently do not know the identity of this region, and we are now taking steps to characterize the nature of these cells. At this point, we can only speculate that they could be a previously undescribed population of neural precursors. Alternatively, they might be a signalling center in developing embryos. We are now testing whether these cells also express AAV receptors, for instance, as well as other markers that could indicate their mitotic status.

## Discussion

Endogenous viral elements (EVEs) are remnants of ancient viral infections found in genomes across the domain of life^39^. Viral integrations are typically somatic, but if they occur in the host’s germline, they can get vertically transmitted from parent to offspring. If these integrations are deleterious, they will presumably get excised, fragmented, or disarmed by mutations. Similarly, if they are neutral, they will also accumulate mutations over evolutionary time. However, if they are advantageous, they could be co-opted to serve new physiological functions and potentially get fixed in the genome.

Viruses that produce double-stranded DNA intermediates that integrate into a host’s genome, including retroviruses, have a higher likelihood of becoming endogenized than other viruses that don’t have an obligate integration step as part of their life cycle. Consistent with this idea, endogenous retroviral elements (ERVs) are a common feature of genomes, especially vertebrate genomes^40^. Improvements in genome sequencing technologies have produced high-quality genome assemblies for species across the animal kingdom, which has revealed that - somewhat surprisingly - viruses from every class of the Baltimore classification (not just retroviruses) can be endogenized at a healthy rate^39,41^. These analyses typically look for specific markers, most notably RNA-dependent RNA polymerase, a unique signature of RNA viruses (Baltimore classes III, IV, and V), given that it has the highest sequence conservation across evolution. Other viral classes have common signatures, as well, including polymerase and capsid (class I), replicase (Rep) and capsid (class II, which includes parvoviruses and AAV), gag/pol/env (class VI, retroviruses), and reverse transcriptase/RNase H (class VII).

Here, we report the identification of cephAAVs – a class of endogenous viral elements in the genomes of coleoid cephalopods with sequence and structural similarity to adeno-associated virus (AAV), a single-stranded DNA parvovirus (class II). Endogenized parvoviruses have been identified in many animal genomes, but they usually manifest as fragmented pseudogenes, sometimes with copies of the non-structural replicase (Rep) protein. CephAAVs, however, only have sequences that are obviously homologous to the capsid (cap) protein – we found no compelling evidence of copies of Rep or inverted terminal repeats (ITRs). CephAAVs are of two broad classes – a shorter decapod-type found in both decapods and octopods, and a longer octopod-type found largely in octopods, but also in a few decapods. Almost every coleoid genome had a full-length (judged by homology to AAV cap) copy of a cephAAV gene, with no frameshifts or premature stop codons. We also found pseudogene copies of the cephAAV genes in some genomes, particularly those of the octopod-type cephAAV sequence. The fact that a capsid-like sequence is so highly conserved at the amino acid level across cephalopods is intriguing, and we are curious to decipher the function of these cephAAVs.

We found that cephAAV transcripts are expressed in early developmental stages as well as in adults. In adults, they were enriched in the nervous system, both in squids and in octopuses. Although assessed using different methodologies, embryonic gene expression appears to be more broadly distributed across an animal and is distinct from adult gene expression. We also consistently find a unique pattern of high cephAAV expression in the embryonic funnel. These cells are currently unidentified, and we can only speculate on their function. It is possible that these cells only transiently express cephAAV. But another possibility we are considering is that these cells represent a population of neurogenic cells. To our knowledge, however, no cell population fitting this description has been described as a notably distinct proliferative cell population.

Our analysis of publicly available transcriptomes also revealed a pattern that invites speculation about a regulatory function of cephAAV: its expression appears to be generally anticorrelated with that of putative AAV receptor homologs, barring a few exceptions. One possibility to explain this observation is that cephAAV and AAV receptor are transcriptionally co-regulated. However, another, arguably more intriguing, possibility is that cephAAV is a ligand for the putative AAV receptors and that it somehow acts as a long-range signalling molecule. This idea isn’t entirely unprecedented – the neuronal gene *Arc* has been shown to form capsid-like structures that facilitate inter-cellular communication^28,29^. Therefore, we investigated whether cephAAV, too, retained its ancestral ability to form capsids.

The AAV capsid-like sequences identified in this study are highly divergent in amino acid (primary) sequence *vs.* those of AAVs from vertebrate hosts, yet they retain most structural elements of a capsid protein, including some of the interfaces needed to form homooligomers and, potentially, a complete icosahedral capsid-like structure. Modelling of all cephAAVs – both decapod and octopod types – suggested their ability to form homopentamers. However, sequence analysis and structure prediction suggest that the decapod variant of cephAAV might not be able to form complete capsids, as they appear to lack the ability to form homotrimers found in the icosahedral capsid-like structures. On the other hand, the octopod-type cephAAV seems to be capable of forming both homopentamers and homotrimers, which can be put together to form an icosahedral capsid-like structure.

Since these sequences have not been previously reported or studied, the function of these endogenous AAV-like genes remains unknown. EVEs, in general, remain vastly understudied, and the handful of known examples have diverse functions. For example, syncytin genes have repeatedly evolved in mammalian lineages and correlate with the evolution of the placenta and, in turn, live birth^42^. These genes are homologous to the *env* proteins of retroviruses and are thought to facilitate the cell-to-cell fusion required to form the placental syncytium (syncytiotrophoblast). Another well-studied EVE is *Arc*, which is related to the retroviral *gag* (capsid) gene. *Arc* is involved in synaptic plasticity, and is thought to form exosomes that transfer RNA molecules between neurons during the process. *Arc,* too, appears to have independently evolved in different lineages, as the vertebrate and invertebrate versions share little sequence identity^28,43^.

No *Arc* homolog has been identified in cephalopods. Intriguingly, cephAAVs are enriched in the nervous system of adult cephalopods, especially in the vertical lobe, which is thought to be functionally homologous to the mammalian hippocampus^34,35^. This is suggestive of a fundamental role played by captured viral elements in higher-order cognition. It is appealing to imagine that cephAAV is regulated by neuronal activity, much like *Arc* is in the hippocampus. We are currently testing the possibility that cephAAV is an immediate-early gene by stimulating nervous tissue *ex vivo* and measuring the resulting change in cephAAV transcript levels.

More generally, though, the extent to which viruses have been repurposed for functions in the nervous system remains unclear. We found a number of cephAAV-like genes in the genomes and transcriptomes of arachnids and tubeworms (data not shown), which suggests that endogenized parvovirus capsids might be a more common feature of invertebrate genomes than was previously known. Whether these genes are actively transcribed in the nervous system of these animals remains to be explored.

The work has implications for the field of viral evolution, as well. Given the clear monophyletic descent of the two highly conserved cephAAV lineages across all of Cephalopoda, with each lineage apparently resulting from a parvoviral capture event, this would place the apparent age of Parvoviridae at at least ∼250-350 million years (the distance between decapods and octopods), whereas previous evolutionary studies focused on captured parvoviruses in vertebrate genomes found that the oldest orthogroups were only ∼80-100 million years old {39438719}, although more recent studies on more primeval vertebrate lineages like sharks has an estimated age of up to 300-500 Mya {36445931}. This work extends the study of parvovirus evolution from deuterostome to protostome hosts, and supports an older age for Parvoviridae.

Finally, AAVs are small viruses belonging to the *Parvoviridae* family of viruses, and their biosafety and amenability to engineering have made them the workhorses for both basic biomedical research and human gene therapy. There are still many limitations of existing AAVs, however, including immunogenicity and limited tropism to certain tissues^44^. Our discovery of a diverse new class of AAV-like genes opens the possibility of developing a new generation of viral transduction tools and gene therapy agents. We stumbled onto these genes in the process of developing viral transduction for cephalopods, and we have not excluded the possibility that these virus-like genes embedded in cephalopod genomes might hold the key to unlocking this technology.

## Materials and Methods

### Bioinformatic mining of AAV-like sequences in cephalopod sequence databases

We initially used the AAV2 VP1 capsid protein sequence to query cephalopod genomes (RefSeq Genome database^45^), transcriptomes (Transcriptome Shotgun Assembly database^46^), and proteins (ClusteredNR database^47^) using TBLASTN or BLASTP^48–51^, as appropriate, using the web interface with default settings except for the E-value threshold, which we increased to 1. We then expanded the partial ORF hits to extract full-length ORFs, and used the resulting translated sequences as queries for fresh rounds of TBLASTN and BLASTP. Partial hits were once again extended to extract genomic coordinates and/or transcript sequences containing complete ORFs. These sequences were used for further downstream processing.

### Phylogenetic analysis

Sequences - either cephAAV genes or mitochondrial genomes - were aligned using MAFFT and concatenated. Phylogenetic trees were built with IQ-TREE 3.1.4^52^ under MTMET+F+R4 (metazoan mitochondrial amino acid substitution matrix; empirical frequencies; FreeRate model, 4 rate categories) for the mitochondrial tree, and under GTR+F+G4 (General Time Reversible substitution model; empirical frequencies; discrete Gamma model, 4 rate categories) for the cephAAV trees.

### dN/dS analysis

Gene trees were inferred by maximum likelihood on the codon alignments with IQ-TREE v3.1.4 under GTR+G. Selection was assessed with codeml in PAML v4.10.10^53,54^ (codon frequencies from the F3×4 model, CodonFreq = 2; κ and branch lengths estimated). Alignment columns containing a gap or ambiguity in any sequence were removed (cleandata = 1), leaving 348 of 447 codons for the decapod-type set and 480 of 574 for the octopod-type set. This removed the Gln/Pro repeats and indels, leaving the conserved core of each protein. The following models were fitted to each set: M0: one ω for all sites and branches; M1a: nearly neutral; M2a: positive selection; M7: beta-distributed ω; M8: beta plus an extra class with ω ≥ 1; and M8a: beta plus an extra class with ω fixed at 1. Likelihood-ratio tests used 2ΔlnL against a χ² distribution: M1a vs M2a (2 degrees of freedom), M7 vs M8 (2) and M8a vs M8 (1). M8 was started from ω = 0.4 and ω = 2 to guard against local optima, and the run with the higher likelihood was used. Per-codon ω is the naive empirical Bayes posterior mean under M8, and positively selected sites were defined as codons with Bayes empirical Bayes Pr(ω > 1) > 0.95.

### Structure prediction and analysis

Protein structure prediction was performed using AlphaFold3^24^ run on the Texas A&M University (TAMU) ACES cluster via NSF ACCESS^55^. The default settings for AlphaFold3 only found fragmented sequences for multiple sequence alignment, and a single template, which it used to produce its prediction. Therefore, we generated multiple sequence alignments using our curated list of identified cephalopod AAV-like protein sequences and provided the appropriate MSA corresponding to each query as the unpaired MSA input to the AlphaFold3 model. Predictions were made only using the MSA, as template search was turned off. We generated a multiple sequence alignment using MAFFT v7.526 (2024/Apr/26)^56^. The effective number of sequences (N_eff) in the MSAs provided to AlphaFold3 ranged between 17-20. All structures were predicted using 5 identical seeds (1-5), each of which provided 5 predicted models. Of these 25 models, the best one was selected as the one with the highest ranking score. pLDDT and PAE scores for each prediction were evaluated for each model to assess the quality and confidence of the predicted models. Models were independently run for sequences with and without the leading N-terminus intrinsically disordered regions (IDRs), and for homomer prediction. A custom Python code was used to extract and apply to other structures the symmetry transformation used to generate a capsid assembly from an asymmetric unit of AAV VP3 (PDB: 1LP3). Structure comparisons were performed with reference to the asymmetric unit and complete assembly of AAV2 (PDB: 1LP3) using PyMOL (version 3.1.0) or UCSF ChimeraX (version 1.10.1).

### Bulk transcriptome analysis

We obtained raw FASTQ files from tissue-specific bulk RNAseq data deposited under BioProject PRJNA641326 for *D. pealeii* (SRA run accessions downloaded: SRR18071786, SRR18071787, SRR18071788, SRR18071789, SRR18071790, SRR18071791, SRR18071792, SRR18071793, SRR18071794, SRR18071795, SRR18071796, SRR18071797, SRR18071798, SRR18071799, SRR18071800, SRR18071801, SRR18071802, SRR18071803, SRR18071804, SRR18071805, SRR18071806, SRR18071807, SRR18071808, SRR18071809, SRR18071810, SRR18071811, SRR18071812, SRR18071813) and PRJNA285380 for *O. bimaculoides* (SRR accessions used: SRR2045866, SRR2045870, SRR2047107, SRR2047109, SRR2047111, SRR2047114, SRR2047116, SRR2047118, SRR2047120, SRR2047122, SRR2048495, SRR2048496, SRR2048497, SRR2048498, SRR2048521, SRR2048522, SRR2048523, SRR2048524, SRR2048525) from the European Nucleotide Archive^57^ using the download script for selected runs. In order to quantify cephAAV gene expression in these species, we first obtained the latest versions of the genomes and annotations of these species. For *D. pealeii*, this corresponded to the JGI Dpe v2.1^58^ and for *O. bimaculoides*, this corresponded to the NCBI RefSeq assembly GCF_046866305.1. The annotations were then inspected for the genomic coordinates of cephAAV, using the intersect function of bedtools (v2.30.0) on the annotation GTF and a GTF derived from the miniprot (version 0.13-r248)^59^ alignment of cephAAV protein to each species’s respective genome. If no annotation was found, cephAAV’s coordinates were formatted using AGAT (v1.4.0)^60^ script agat_convert_sp_gff2gtf.pl, added to the source GTF and modified to encode its coding sequence (CDS) as an “exon” for programs downstream to correctly identify and quantify reads that align to this region.

Having added the cephAAV annotation to the source GTF, each genome was indexed using STAR (version 2.7.11b)^61^, after which reads from each RNAseq dataset were aligned to the indexed genome, also using STAR. Reads that aligned to all the annotated genes were quantified using featureCounts (v2.1.1)^62^, and counts normalized using DESeq2 (version 1.50.2)^63^. Data were visualized using custom Python code.

### Nuclear localization sequence annotation

NLS annotations were performed with cNLSMapper (https://nls-mapper.iab.keio.ac.jp/cgi-bin/NLS_Mapper_form.cgi)^64^ using default parameters.

### Animal care

The use of cephalopods for research isn’t currently regulated by the United States. Nevertheless, the Marine Biological Laboratory (MBL) has implemented strict institutional policies to ensure cephalopod welfare and also minimize the excess use of animals for unnecessary duplication of previous work. We abided by these policies, and all procedures were conducted in accordance with the oversight of the Marine Biological Laboratory’s Institutional Animal Care and Use Committee (approved IACUC Protocols 24-07C and 26-11G).

*D. pealeii* embryos were obtained from the Marine Resources Center (MRC) at the Marine Biological Laboratory (MBL). They were obtained as fertilized egg capsules (“fingers”) and they were cultured at 18°C in 60mm plastic Petri dishes lined with 1% agarose and filled with aerated filtered natural seawater (FNSW) supplemented with a 1:100 dilution of Penicillin-Streptomycin (10,000 U/mL) (Invitrogen/GIBCO, catalog no. 15140122). Embryos were de-jellied and dechorionated prior to experimental use.

### RNA extraction

Dejellied and dechorionated embryos were lysed and homogenized in 0.5ml TRIzol reagent (Invitrogen, catalog no. 15596026). Samples were either incubated for 5 minutes or stored at 4°C overnight before proceeding. 0.1ml of chloroform was added to samples in TRIzol, and the sample was centrifuged for 15 minutes at 12,000g at 4°C for phase separation. Only the aqueous phase was used for further processing. RNA was then purified using a Promega Maxwell RSC Instrument (catalog no. AS4500) and the Maxwell RSC Viral Total Nucleic Acid Purification Kit (catalog no. AS1330, lot 140529). RNA quality was quantified using a Promega QuantiFluor RNA system (catalog no. E3310).

### RT-PCR

Reagents from Promega’s GoTaq 2-step RT-qPCR system (catalog no. PRA6010) was used to reverse transcribe RNA purified from *D. pealeii* embryos as described above. A standard PCR was then performed using the cDNA template and Promega’s GoTaq Green HotStart Master Mix (catalog no. M7423). Two sets of primer pairs were used to amplify DpeaAAV, as follows: DpeaAAV_F1 - AGCGGTAACACAACATCAACAG and DpeaAAV_R1 - TTCTCGACCAGCTTGACCCA; DpeaAAV_F2 - AACCTCCAAGACACGTTCATG and DpeaAAV_R2 - TTCCATCCAGTAGTCAACCCAG. A calculated annealing temperature of 61°C and 1 minute of extension time were used for 25 cycles of the amplification protocol. The F1/R1 pair was expected to produce a 198bp-long amplicon, whereas the F2/R2 pair was expected to produce a 213bp long amplicon. Amplicon size was checked using agarose gel electrophoresis.

### In situ Hybridization Chain Reaction (HCR)

Custom HCRv3.0^37^ split probes were designed using the open-source ÖzpolatLab-HCR “*in situ probe generator*” code^65–67^, and non-specific binding tested by BLASTing the designed probes against the reference genome and transcriptome of *D. pealeii*. *DpeaAAV* probes were designed to use the B5 split-initiator sequences, *elav4* probes to use the B2 initiator, and *ChAT* probes the B1 initiator. Probes were ordered as oPools from Integrated DNA Technologies (IDT) and reconstituted to 1µM in Nuclease-Free Water (Invitrogen, catalog no. 10977015). HCRv3.0 buffers were obtained from Molecular Instruments.

Whole-mount multiplexed *in situ* hybridization chain reaction (HCR) was performed following a published protocol that was itself a modified version of the protocol recommended by Molecular Instruments^11^. Briefly, *D. pealeii* embryos were dechorionated and anaesthetized in a 1:1 mixture of filtered natural sea-water (FNSW) and 7.5% MgCl_2_ (final concentration: 3.75%) at room temperature for 10 minutes. Anaesthetized embryos were then transferred to freshly-prepared 4% paraformaldehyde (Electron Microscopy Science; catalog no. 15714) in FNSW and stored at 4°C overnight (or up to 48 hours). Fixed animals were washed in 1X RNase-free PBS (Invitrogen, catalog no. AM9624) + 1% Tween-20 before being transferred to high-SDS hybridization buffer (200mg/L heparin (Thermo Scientific, no. A16198.03), 5 g/liter yeast RNA (Roche Diagnostics, no. 10109223001), 50% formamide (Sigma-Aldrich, no. F7503), 2.5% SDS in 5× SSCT) in glass vials and stored at -20°C until needed.

Vials with embryos were thawed (37°C) and incubated in Hybridization Buffer (Molecular Instruments) for at least 30 minutes (37°C) prior to the addition of the probe mixture. This mixture had 12.5 nM of each probe in the multiplex, diluted in Hybridization Buffer (Molecular Instruments). Embryos were incubated in the probe mixture overnight at 37°C. The following day, the probe mixture was replaced by Probe Wash Buffer (Molecular Instruments) and embryos were thoroughly washed – 2×5 minutes, 2×15 minutes, 2×30 minutes, and finally 1×60 minutes – at 37°C. Embryos were washed in 5X SSCT (SSC + 0.1% Tween-20) at room temperature before being incubated in Amplification Buffer (Molecular Instruments) for at least 20 minutes, also at room temperature. Embryos were then incubated in the appropriate mixture of hairpins (diluted in Amplification Buffer) overnight at room temperature and protected from light. Finally, the next day, hairpins were recovered and the embryos subjected to a series of washes with 5X SSCT at room temperature – 2×5 minutes, 2×15 minutes, and 2×30 minutes. Embryos were stored in 5X SSCT at 4°C until ready for imaging. Prior to imaging, samples were mounted on a coverslip in 50% glycerol. Confocal imaging was performed using a Leica Stellaris 8 STED at the Central Microscopy Facility (CMF) at the Marine Biological Laboratory (MBL) in Woods Hole.

Image analysis was performed using Fiji^68^.

## Acknowledgements

This project would not have come about without the many fruitful initial discussions with many members of the cephalopod research community, including Joshua Rosenthal, Tessa Montague, Cris Niell, Judit Pungor, Carrie Albertin, Bret Grasse, Cliff Brangwynne, Yoonji Kim, and Eric Edsinger, as well as members of the Looger lab who have provided consistent critical feedback throughout the design and execution of this project.

This work was primarily supported by the Howard Hughes Medical Institute (L.L.L.) and startup funding from UC San Diego (L.L.L.). This research was also supported by the Marine Biological Laboratory in Woods Hole, MA, especially through competitive fellowship funds from the Grass Foundation, Kavli Foundation, Elisabet Samuelsson Director’s Discretionary, and The Laura and Arthur Colwin Endowed Summer Research Fellowship (A.V.).

We are also grateful to the Marine Resources Center at the MBL, especially Lisa Abbo and Bret Grasse and team for their support with animal resources. We would also like to thank Carrie Albertin, Jessica Stock, Guilherme Gainett, and Gabrielle Winters-Bostwick for help and advice with HCR experiments. Parts of this work were supported by the Promega Corporation, both via gifted reagents and technical advice. Special thanks to Melanie Preston, Jennifer Mook, and Laura Alexander from the Promega Corporation for their support with work using the Maxwell RSC Instrument. We are grateful to Hyun Ah Yi at the Viral Tools Shared Resource at HHMI Janelia Research Campus for her attempts to produce cephAAV virions, although this has been unsuccessful to date.

This work used the Expanse cluster at San Diego Supercomputer Center (SDSC) and the ACES cluster at Texas A&M University (TAMU) through allocation BIO250142 from the Advanced Cyberinfrastructure Coordination Ecosystem: Services & Support (ACCESS) program, which is supported by U.S. National Science Foundation grants #2138259, #2138286, #2138307, #2137603, and #2138296.

## Statement of AI Use

The authors declare that during the preparation of this work, we used ChatGPT for suggestions for synonyms and for rephrasing complex sentences for clarity. We also used Claude and Claude Science to generate custom Python scripts for analysis and data visualization, and for help with some statistical analysis. The manuscript has not been passed through AI models in large chunks, nor in its entirety. No sections were written by AI. The authors have reviewed AI outputs and take full responsibility for the content published herein.

## Code Availability

Custom Python code is available through the GitHub repository associated with this project on the Looger Lab account.

## Author Contributions

A.V. – Conceptualization; Methodology; Investigation; Formal analysis; Validation; Data Curation; Writing – Original Draft; Writing – Review and Editing; Visualization; Supervision; Project administration; Funding acquisition;

N.G.B. – Methodology; Investigation; Formal analysis; Validation; Data Curation; Writing – Review and Editing; Visualization; J.F.M. – Methodology; Investigation; Formal analysis; Validation; Data Curation; Writing – Review and Editing;

L.L.L. – Conceptualization; Methodology; Investigation; Formal analysis; Validation; Data Curation; Writing – Original Draft; Writing – Review and Editing; Visualization; Supervision; Project administration; Funding acquisition

