## Supplementary Figures for "An endogenous viral capsid-derived gene in the nervous systems of coleoid cephalopods"

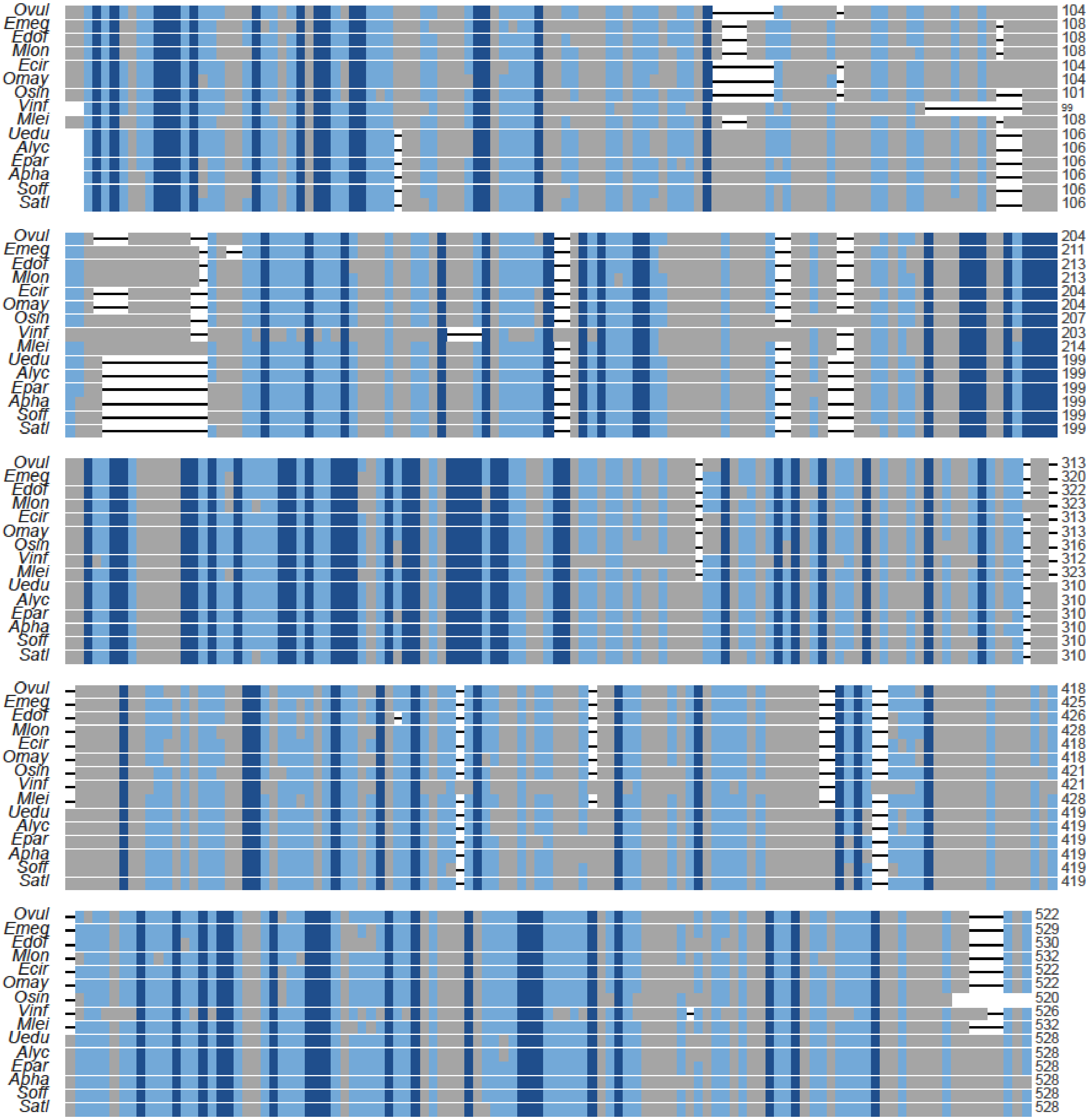


**Supplementary Figure 1. Multiple sequence alignment of octopod-type cephAAVs.** Multiple sequence alignment of full-length octopod-type cephAAV proteins from 15 cephalopod species – *Octopus vulgaris* (*Ovul*), *Enteroctopus megalocyathus* (*Emeg*), *Enteroctopus dofleini* (*Edof*), *Muusoctopus longibrachus* (*Mlon*), *Eledone cirrhosa* (*Ecir*), *Octopus maya* (*Omay*), *Octopus sinensis* (*Osin*), *Vampyroteuthis infernalis* (*Vinf*), *Muusoctopus leioderma* (*Mlei*), *Uroteuthis edulis* (*Uedu*), *Acanthosepion lycidas* (*Alys*), *Eumandya parva* (*Epar*), *Acanthosepion pharaonis* (*Apha*), *Sepia officinalis* (*Soff*), and *Sepia atlanticus* (*Satl*). Alignment tiles are color-coded by identity across all sequences: positions identical across all sequences are shown in dark blue; those with ≥ 70% identity across sequences are in light blue; residues that are not conserved are in gray; gaps are shown as thin black lines. The numbers on the right indicate the residue index of the final amino acid of the individual protein sequence in that row.

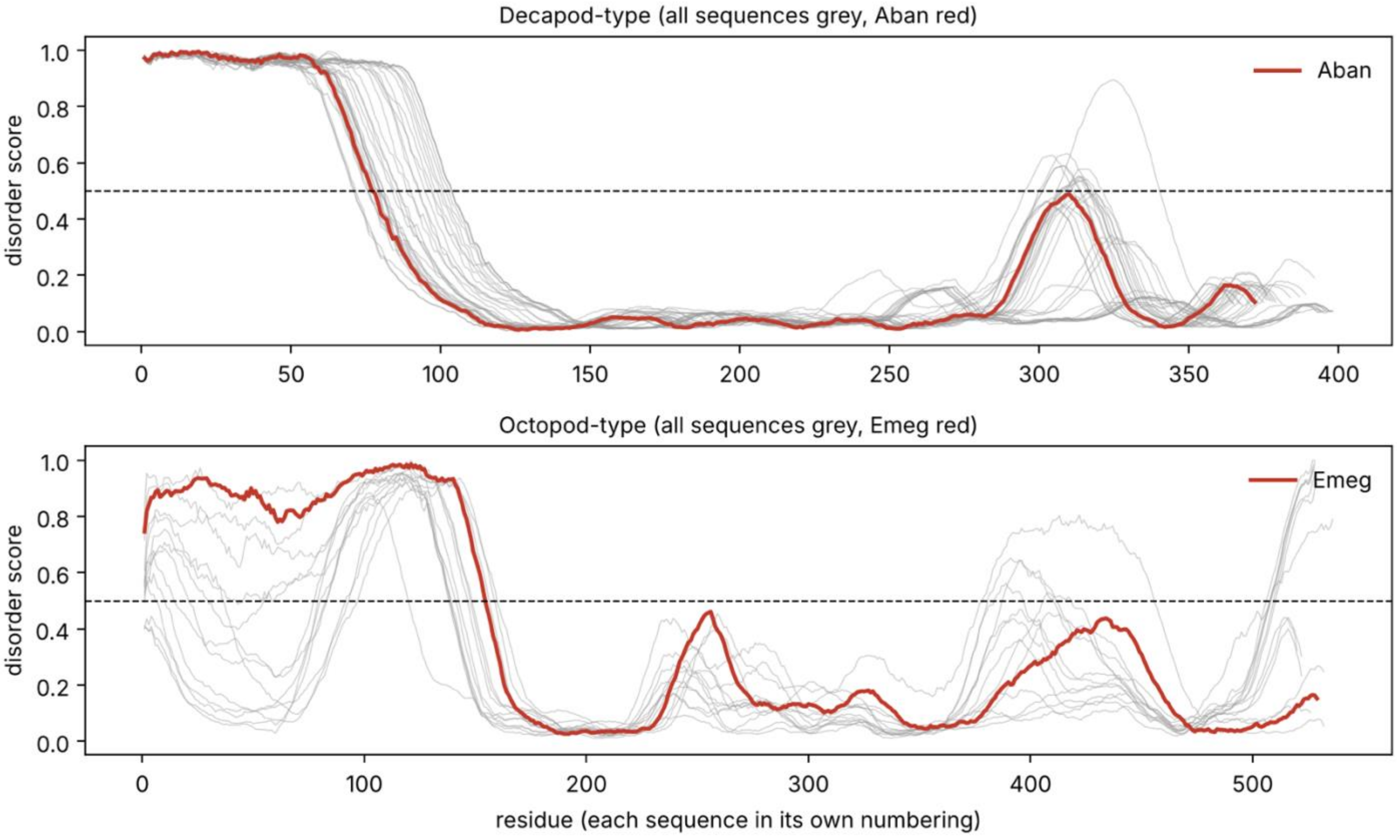


**Supplementary Figure 2.** Predicted intrinsically disordered regions (IDRs) across the coding sequences of decapod-type (top) and octopod-type (bottom) cephAAV sequences. Individual sequence traces are shown in light gray; a representative sequence from each family is shown in red and labeled. Both families have N-terminal IDRs of 50-175 amino acid length; decapod-type sequences have an IDR of ~20-50 aa at approximately position 310. Octopod-type sequences have an IDR at the C-terminus and 2 or 3 internal IDRs.

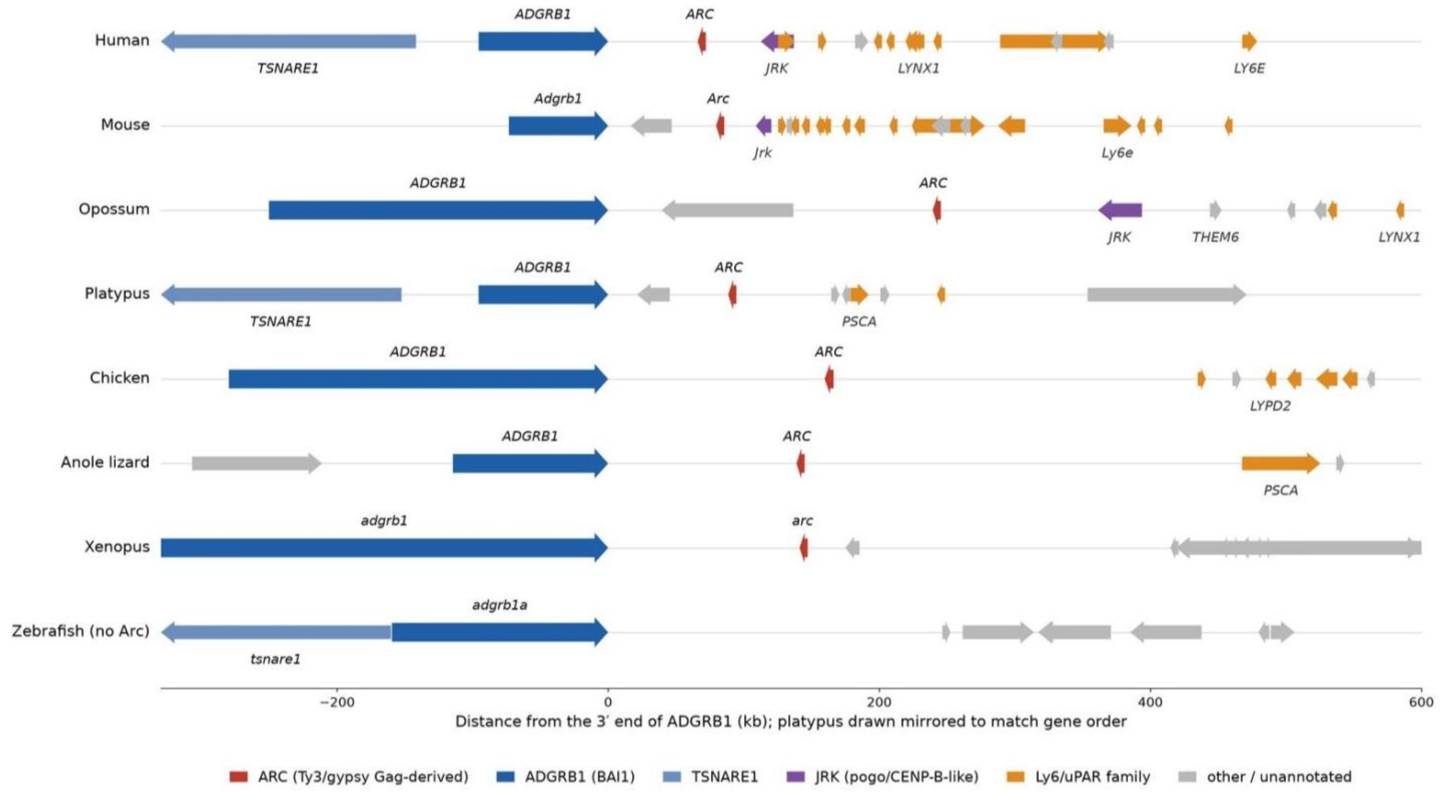


**Supplementary Figure 3.** Syntenic blocks around the vertebrate *Arc* gene for representative species. The genomic locus flanking *Arc* has a highly conserved subset of genes across vertebrate genomes. *ADGRB1* (dark blue) is between 60-240 kb downstream of *Arc* (red) on the opposite strand in every tetrapod examined, from frogs to humans. Moreover, *JRK* (purple) sits upstream of *Arc* in all mammals (except platypuses).

A

| | | | | | | |
|---|---|---|---|---|---|---|
| *AAV-1* | 50 | YKYLGPF | NGLDKGEPVNAADAAALE | HDKAY | DQQLKAGDNPYLRYNHADAEF | 100 |
| *AAV-2* | 50 | YKYLGPF | NGLDKGEPVNEADAAALE | HDKAY | DRQLDSGDNPYLKYNHADAEF | 100 |
| *AAV-3* | 50 | YKYLGPG | NGLDKGEPVNEADAAALE | HDKAY | DQQLKAGDNPYLKYNHADAEF | 100 |
| *AAV-4* | 49 | YKYLGPG | NGLDKGEPVNAADAAALE | HDKAY | DQQLKAGDNPYLKYNHADAEF | 99 |
| *AAV-5* | 49 | YNYLGPG | NGLDRGEPVNRADEVARE | HDISY | NEQLEAGDNPYLKYNHADAEF | 99 |
| *AAV-6* | 50 | YKYLGPF | NGLDKGEPVNAADAAALE | HDKAY | DQQLKAGDNPYLRYNHADAEF | 100 |
| *AAV-7* | 50 | YKYLGPF | NGLDKGEPVNAADAAALE | HDKAY | DQQLKAGDNPYLRYNHADAEF | 100 |
| *AAV-8* | 50 | YKYLGPF | NGLDKGEPVNAADAAALE | HDKAY | DQQLQAGDNPYLRYNHADAEF | 100 |
| *AAV-9* | 50 | YKYLGPG | NGLDKGEPVNAADAAALE | HDKAY | DQQLKAGDNPYLKYNHADAEF | 100 |

B

| | | | | | | | |
|---|---|---|---|---|---|---|---|
| *Ovul* | 1 | MPLHLPG | YNYCGPY | TNNLQKHPVNELDKCCQI | HDIEY | GKKDVNIVEADNK | 50 |
| *Emeg* | 1 | MPLHLPY | YNYCGPF | TKDYTKEPTNTPDNCCKT | HDLEH | TKDDTTARDADIN | 50 |
| *Edof* | 1 | MPLHLPH | YNYCGPF | TKDYTKEPINTLDNCCKT | HDLDY | TKDDITVRQADNK | 50 |
| *Mlon* | 1 | MPLHLPY | YNYCGPF | TKDYDKDPINTLDNCCRT | HDLEY | SNEEIDTRQADTN | 50 |
| *Ecir* | 1 | MPLHLPG | YNYCGPY | TNNLQKQPVNELDKCCQI | HDIEY | GKTEVDIAEADNR | 50 |
| *Omay* | 1 | MPLHLPG | YNFCGPY | TTNLHAKPVNELDKCCQI | HDIEY | GKKDIDIQKADNN | 50 |
| *Osin* | 1 | MPLHIPG | YNYCGPY | TKDLEREPVNDLDNCCRE | HDIAY | GANEISKLEADKQ | 50 |
| *Vinf* | 1 | --MHFPG | TNYCGPF | TKNLKRKPLSAIDKCCRT | HDLQY | GNKRISTTEADDE | 48 |
| *Mlei* | 1 | MPLHLPH | YNYCGPF | TKDYTKEPINTLDNCCKT | HDLDY | TKDDITVREADNK | 50 |
| *Uedu* | 1 | --MHFPG | TNYCGPF | TNDFNAEPLNEIDACCRT | HDLDY | -DTDISTIHADYK | 47 |
| *Alyc* | 1 | --MHFPG | TNYCGPF | TNDFNAEPLNEIDACCRT | HDLDY | -DTDISTIHADYK | 47 |
| *Epar* | 1 | --MHFPG | TKFCGPF | TTDLNAEPLNAIDACCKT | HDLDY | -DTEISTVDADYK | 47 |
| *Apha* | 1 | --MHFPG | TRFCGPF | TRDLHADPLNAVDACCKT | HDIDY | -DTDIATIDADYK | 47 |
| *Soff* | 1 | --MHFPG | TRFCGPF | TSDLDVLPLNDVDACCKT | HDLDY | -DTDISTVDADYK | 47 |
| *Satl* | 1 | --MHFPG | TRYCGPF | TNDFTAEPLNEIDACCRT | HDLDY | -DTSIDTTEADYK | 47 |

**Supplementary Figure 4**. Conserved PLA2 domain motifs in **(A)** vertebrate AAV capsids’ VP1u region, and **(B)** octopod-type cephAAV N-terminus. The $Ca^{2+}$-binding domain has a YxYLGP[F/G] motif in vertebrate AAVs and a more variable [T/Y]xYCGP[F/Y] motif in octopod-type cephAAVs. Both vertebrate AAV VP1u and octopod-type cephAAVs have a PLA2 catalytic site HDxxY motif. The amino acid position at the start and end of each row of the alignment are indicated by the numbers alongside. Cephalopod species names are shortened, as in Supplementary Figure 1.

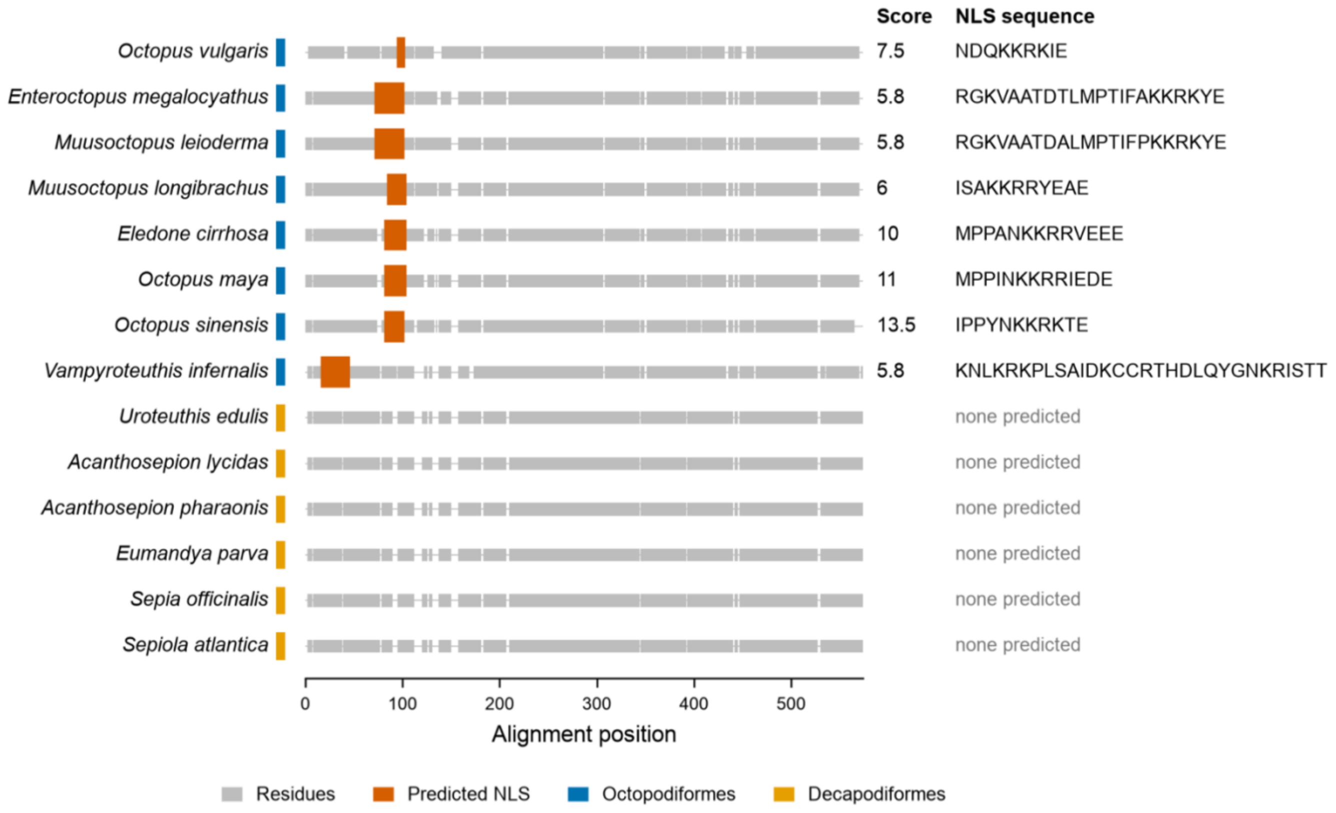


**Supplementary Figure 5**. Predicted nuclear localization sequence (NLS) annotations in octopod-lineage cephAAV genes. Strong NLS sequences are present in octopods (octopus and vampire squid), but absent in decapods.

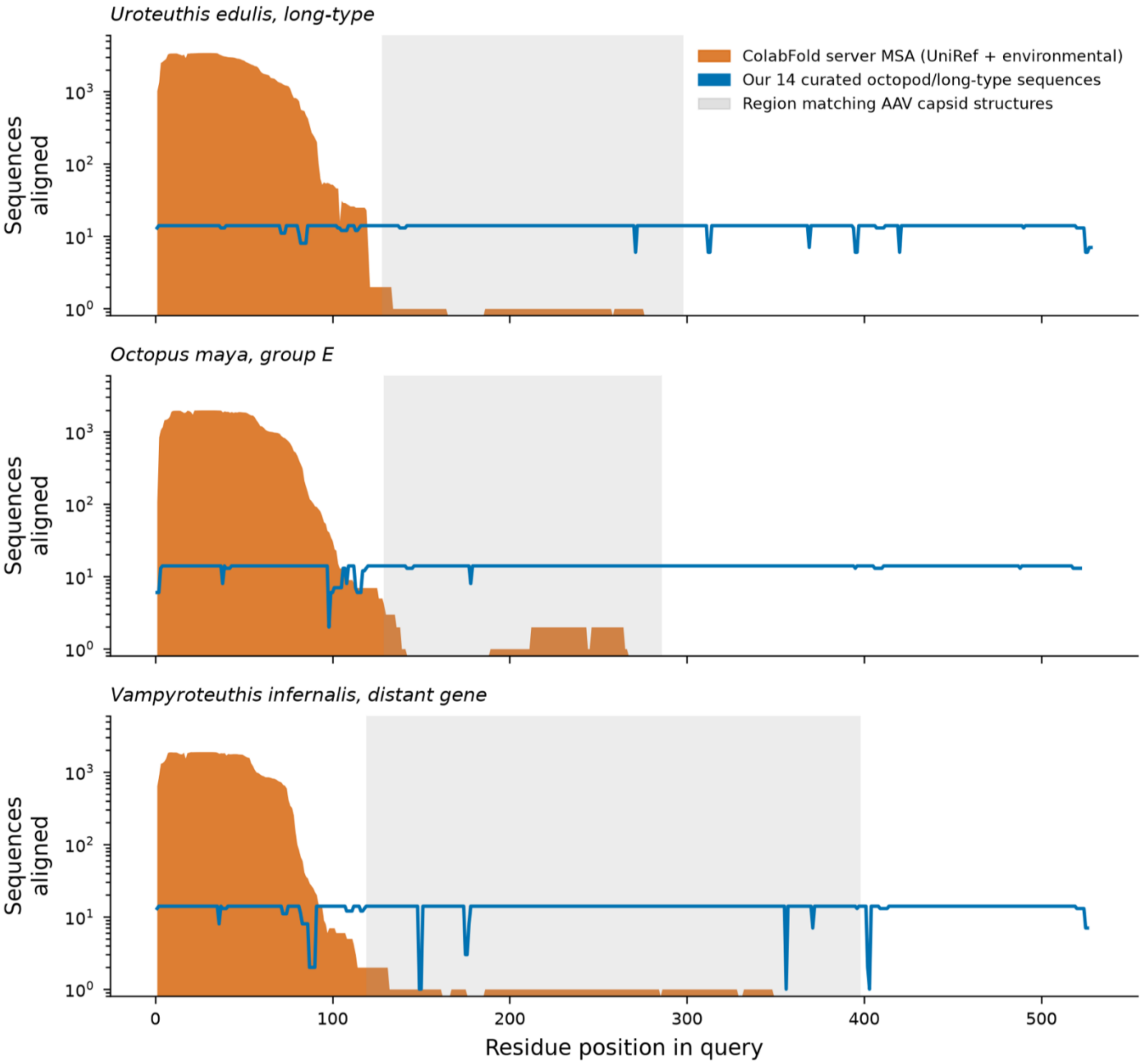


**Supplementary Figure 6. The default AlphaFold3 database doesn’t capture much sequence related to cephAAVs.** Number of sequences from the AlphaFold3 database (orange) and our curated MSA (blue) that aligned along the length of the cephAAV protein sequence for three octopod-type cephAAV query sequences – *Uroteuthis edulis* (top), *Octopus maya* (middle), and *Vampyroteuthis infernalis* (bottom). The gray region indicates the section of each cephAAV sequence that matched the AAV capsid structures.

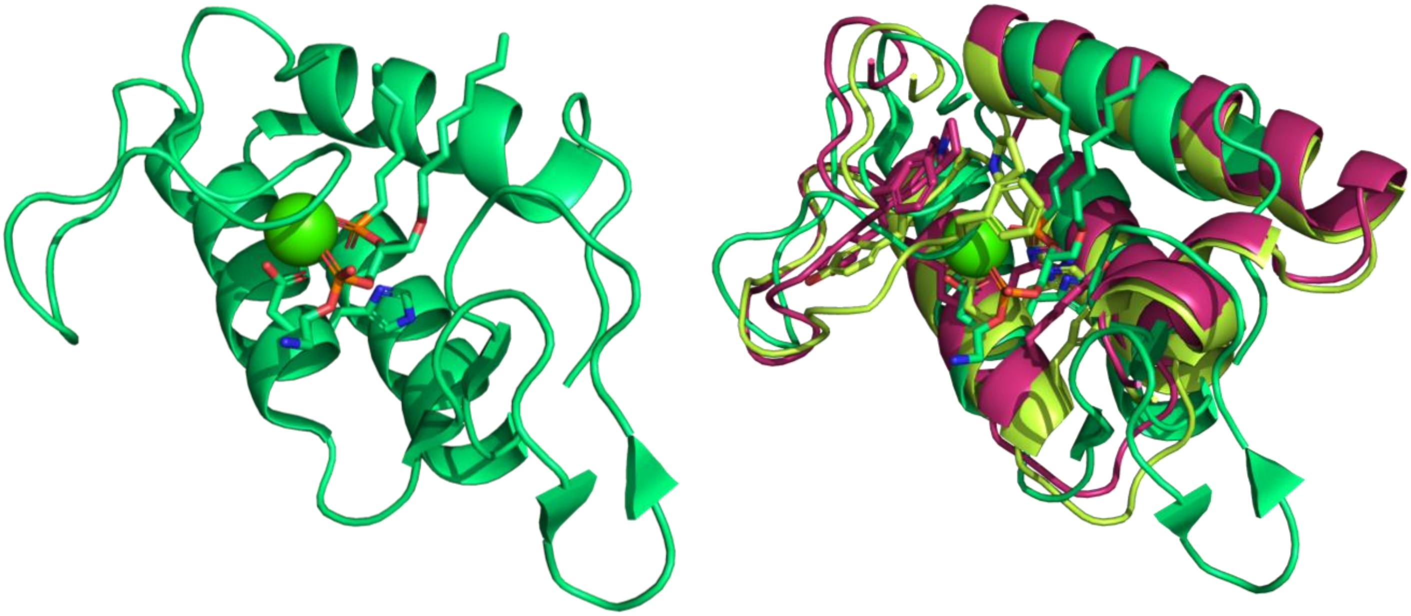

**Supplementary Figure 7**. Predicted structures of the PLA2 domains from representative octopod-lineage cephAAV sequences. **(A)** Bee venom PLA2 (PDB: 1POC). Active site histidine/aspartate, $Ca^{2+}$ ion, and bound phospholipid transition-state analogue shown as sticks and sphere. **(B)** 1POC (green) superimposed with PLA2 domains from *Sepia officinalis* (red) and *Acanthosepion lycidas* (yellow). Active site residues, $Ca^{2+}$-binding residues, and lipid-binding residues are highly conserved and similarly oriented.

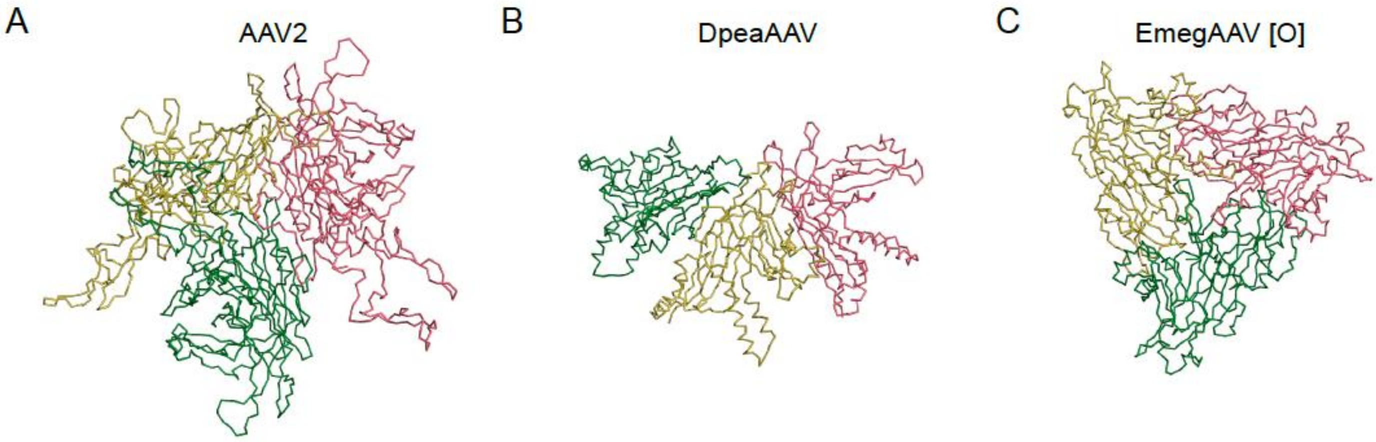


**Supplementary Figure 8. Predicted cephAAV 3-fold symmetry axes are different from that of AAV2. (A)** Arrangement of VP3 monomers at the 3-fold symmetry axis interface of the AAV2 capsid assembly (PDB: 1LP3). Each of the 3 chains at the interface are identified using a different color. **(B)** AlphaFold3 prediction of homotrimer formed by DpeaAAV-ΔN. **(C)** AlphaFold3 prediction of the homotrimer formed by EmegAAV [O]-ΔN.

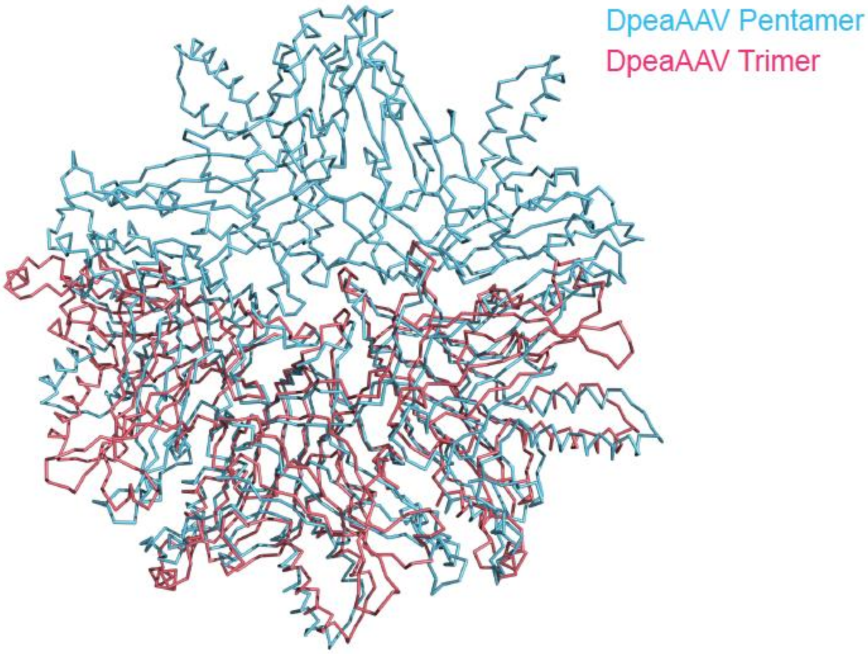


**Supplementary Figure 9. Predicted DpeaAAV homotrimer is a subset of the complete AAV-like homopentamer.** The predicted DpeaAAV homopentamer (cyan) and the predicted homotrimer (magenta) aligned and overlaid on the same coordinates. The predicted homotrimer has a low ipTM score, and is a three-part subset of the complete AAV-like homopentamer.

A

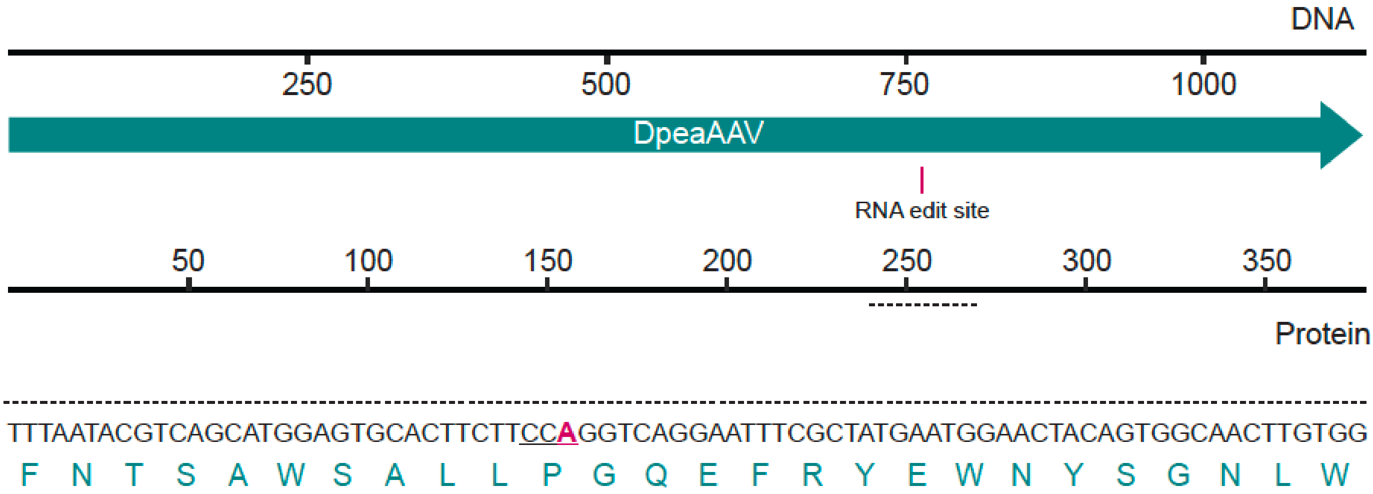


B

| Tissue_type | Coverage-q30 | MeanQ | BaseCount[T,G,C,A] | Frequency | P-value |
|---|---|---|---|---|---|
| Giant_Fiber_Lobe | 370 | 48.07 | [0, 223, 0, 147] | 0.6 | 4.08E-87 |
| Vertical_Lobe | 364 | 45.28 | [0, 48, 0, 316] | 0.13 | 1.81E-14 |
| Optic_Lobe_Early | 179 | 48.02 | [0, 62, 0, 117] | 0.35 | 1.35E-20 |
| Optic_Lobe_Late | 185 | 44.9 | [0, 49, 0, 136] | 0.26 | 1.32E-15 |
| Brachial_Lobe | 120 | 43.93 | [0, 27, 0, 93] | 0.23 | 2.32E-08 |
| Stellate_Ganglion | 230 | 47.69 | [0, 84, 0, 146] | 0.37 | 2.39E-28 |
| Supraesophagial_brain | 137 | 48.61 | [0, 38, 0, 99] | 0.28 | 4.24E-12 |
| Buccal_Lobe | 159 | 45.86 | [0, 45, 0, 114] | 0.28 | 2.04E-14 |
| Subesophageal_brain | 193 | 48.35 | [0, 67, 0, 126] | 0.35 | 2.64E-22 |

**Supplementary Figure 10. The sole *bona fide* RNA editing site in DpeaAAV transcripts leads to a synonymous mutation. (A)** Location of an RNA edit site (magenta) along the DpeaAAV gene and protein. The DNA and protein coordinates are shown above and below the ORF (teal arrow), respectively. The dashed line indicates the region that is zoomed in below to show the exact DNA sequence at its translation. The edited adenosine in the DNA sequence is shown in magenta. The edit leads to a synonymous mutation, so there is no recoding of the translation. **(B)** A-to-I RNA edits identified in neural tissues from bulk transcriptomes of adult *D. pealeii* (data from Albertin *et al.*, 2022). “coverage-Q30” indicates how much high-quality read evidence there is for the site. “meanQ” refers to the mean Q-score of the reads. “BaseCount” tallies what bases were called at the position. “Frequency” is the fraction of transcripts with the edit. “P-value” indicates the statistical confidence of the detected edit.

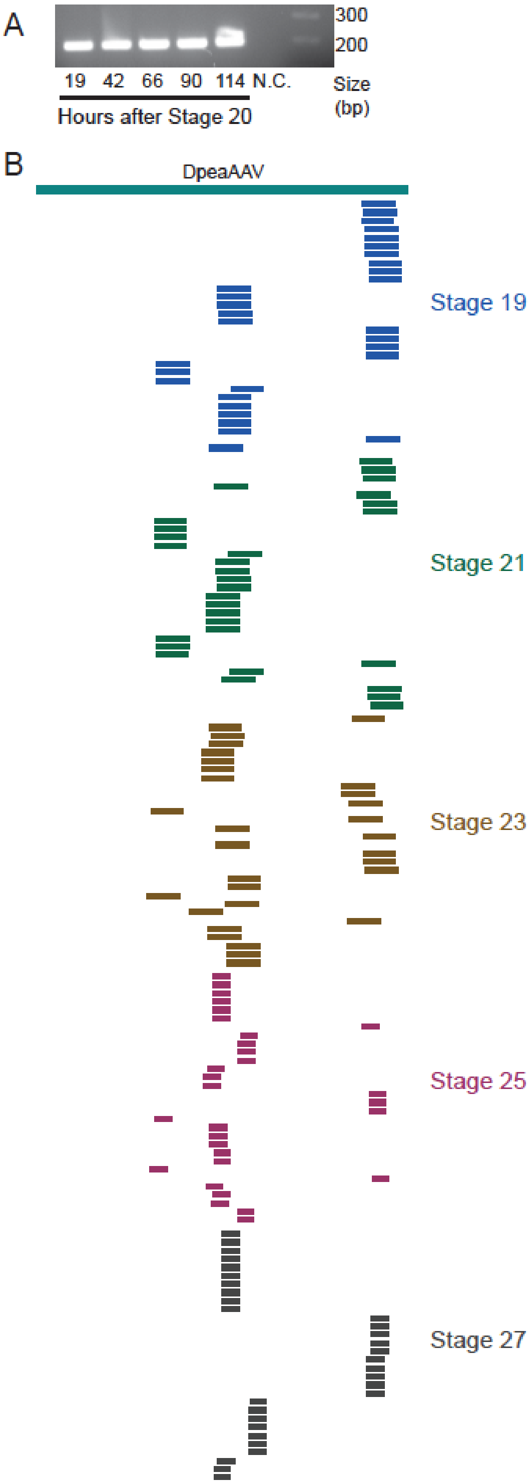



**Supplementary Figure 11. CephAAV transcripts are expressed in *D. pealeii* embryos at early developmental stages. (A)** RT-PCR using primers designed against DpeaAAV transcript sequence. A clear band at the expected amplicon size (198 bp) is observed at each of the time-points stages tested. N.C.: Negative (no template) Control. **(B)** Illumina reads from the *D. pealeii* embryonic eye transcriptomes (Koenig *et al.*, 2016) that map to the DpeaAAV coordinates, color-coded by the stage of embryo from which the RNA was obtained. Only a subset of 30 top reads per stage are shown here, of the hundreds that aligned to these coordinates.

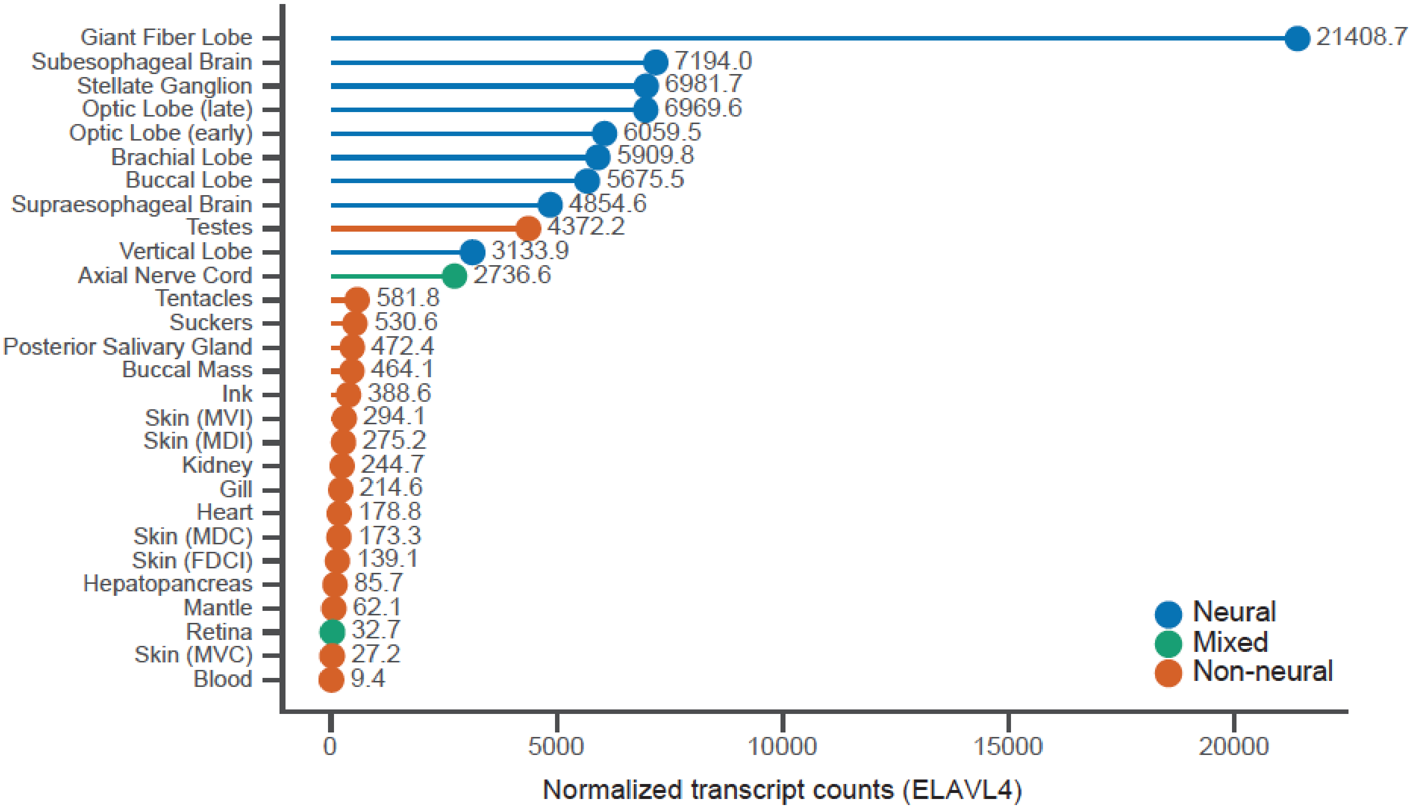



**Supplementary Figure 12. ELAVL4 expression is dominant in the nervous system of adult *D. pealeii*.** Normalized ELAVL4 transcript counts as detected in the bulk transcriptomes of adult *D. pealeii* (data from Albertin et al., 2022). Tissues are color-coded by their type, as assigned in Albertin et al., 2022.

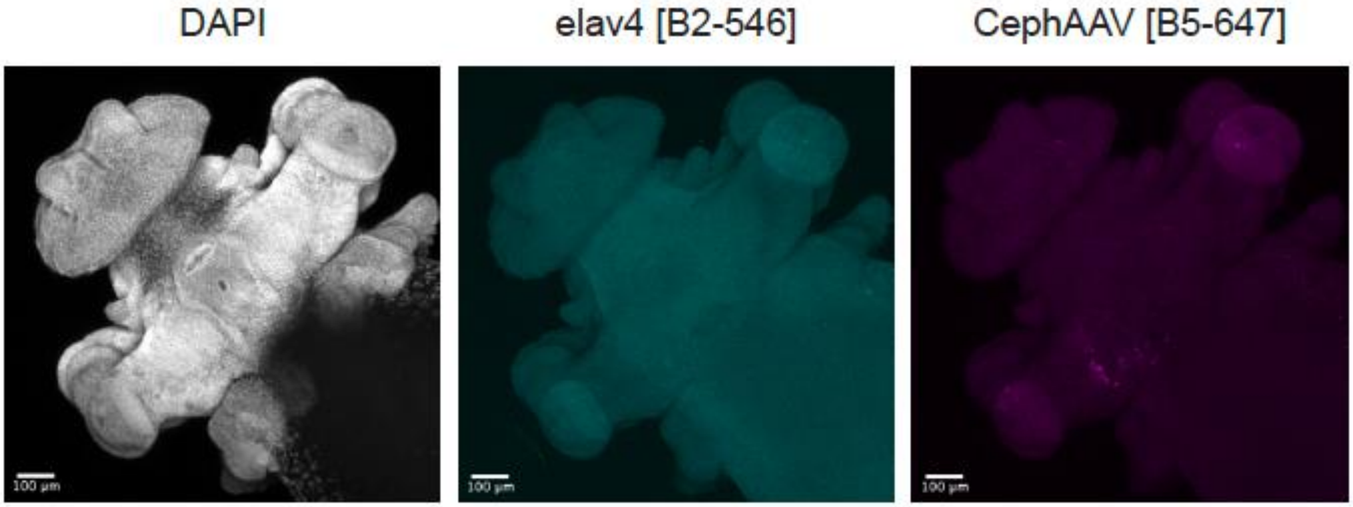



**Supplementary Figure 13. *In situ* HCR negative (no probe) controls imaged under the same imaging settings as test animals.** Panels show a maximum intensity projection of the DAPI (gray), background B2-546 without the use of probes against elavl4 (cyan), and background B5-647 without the use of probes against DpeaAAV (magenta). Scale bar: 100um.

| | **Decapod-type** | **Octopod-type** |
| --- | --- | --- |
| ***Data*** | | |
| Sequences (n) | 37 | 14 |
| Codons analysed (gap-free / total) | 348 / 447 | 480 / 574 |
| Tree length, dN | 0.386 | 1.94 |
| Tree length, dS | 7.23 | 51.75 † |
| Transition/transversion ratio ($\kappa$) | 2.44 | 1.22 |
| Median per-codon $\omega$ (M8) | 0.012 | 0.032 |
| Codons with $\omega < 0.1$ (M8) | 81% | 92% |
| ***One ratio (M0)*** | | |
| $\omega$ (dN/dS) | 0.053 | 0.038 |
| lnL | −7,712.67 | −14,382.63 |
| ***Nearly neutral (M1a) vs. positive selection (M2a)*** | | |
| M1a: $\omega$ of purifying class (proportion) | 0.031 (0.937) | 0.036 (0.974) |
| M1a: neutral class, $\omega = 1$ (proportion) | 0.063 | 0.026 |
| M1a lnL | −7,583.70 | −14,353.57 |
| M2a: proportion of codons with $\omega > 1$ | 0 | 0 |
| M2a lnL | −7,583.70 | −14,353.57 |
| $2\Delta$lnL, M1a vs. M2a | 0.00 (df = 2), $p = 1.00$ | 0.00 (df = 2), $p = 1.00$ |
| ***Beta-distributed $\omega$ (M7) vs. beta + extra class (M8)*** | | |
| M7: beta shape p, q | 0.17, 2.06 | 0.81, 18.3 |
| M7: highest $\omega$ class | 0.41 | 0.13 |
| M7 lnL | −7,531.60 | −14,074.15 |
| M8: extra class $\omega$ (proportion) | 1.00 (0.021) | 1.00 (0.001) |
| M8 lnL ‡ | −7,529.00 | −14,074.03 |
| M8a lnL ($\omega$ fixed at 1) | −7,529.00 | −14,074.03 |
| $2\Delta$lnL, M7 vs. M8 | 5.21 (df = 2), $p = 0.07$ | 0.25 (df = 2), $p = 0.88$ |
| Positively selected sites (Pr > 0.95) | None | None |

† dS saturated in the octopod-type set (tree dS length 51.75): $\omega$ unreliable, likely underestimated.

‡ M8 started from $\omega = 0.4$; better-fitting of two starts reported. Gap-containing columns removed before fitting.

**Supp. Table 1.** Full dN/dS statistics for decapod- and octopod-lineage cephAAV genes. Results from codeml in PAML v4.10.10 (**Methods**). M0: one $\omega$ for all sites and branches; M1a: nearly neutral; M2a: positive selection; M7: beta-distributed $\omega$; M8: beta plus an extra class with $\omega \geq 1$; and M8a: beta plus an extra class with $\omega$ fixed at 1.
